# Aging induces expression of the innate immune regulator *Irak3* in striatal D1 and D2 medium spiny neurons of mice: a single-cell transcriptomic analysis

**DOI:** 10.64898/2026.12.09.772709

**Authors:** Sen Guo, Qianqian Song, Adriaan Bruijnzeel

## Abstract

Aging impairs movement, motivation, reward-based learning, and cognitive flexibility in humans. These brain functions depend in part on the medium spiny neurons (MSNs) of the striatum. Single-cell atlases of the aging mouse brain have so far reported few age-associated changes in these neurons. We reanalyzed the largest published aging atlas (Allen Institute), which compares adult (2 months) and aged (18 months) mice, at the animal level. This approach complements cell-level testing and was used to identify neuronal changes that are robust, cell type-specific, and reproducible. Counts were aggregated by animal and cell type and tested with DESeq2. Specificity was assessed across 201 neuronal groups. Findings were evaluated in independent single-nucleus, bulk, and spatial transcriptomic datasets, and cells were mapped to an adult spatial atlas. D1 and D2 MSNs of the ventral striatum showed an extensive, shared aging signature (1,310 and 897 genes; 5 adult and 5 aged animals; 99% concordant). The top-ranked of 13 MSN-specific genes was *Irak3*, which encodes IRAK-M, a negative regulator of Toll-like receptor and interleukin-1 signaling in immune cells. *Irak3* expression increased 9-fold in D1 and 5-fold in D2 MSNs. Aging generally changes the level of genes that are already expressed in adult neurons. In contrast, *Irak3* was the only one of 32,285 genes that met stringent criteria for low expression in adult and high expression in aged animals in both MSN types. Among neurons, only MSN groups showed this pattern. The increase replicated in MSN nuclei, in bulk caudate putamen, where it was evident by 12 months, and in tissue sections from 24 mice of both sexes. Sensitivity analyses suggested that anatomical sampling and processing day were unlikely to explain the observed increase. Within aged animals, *Oprm1*-positive MSNs showed a smaller aging signature and lower *Irak3* expression than matched *Oprm1*-negative MSNs. Aging induces *Irak3* in striatal MSNs, but not in cortical, hippocampal, midbrain dopaminergic, or striatal cholinergic neurons. In conclusion, this study shows an age-associated induction of the innate immune regulator *Irak3* in striatal D1 and D2 MSNs, and among neurons this increase was specific to MSNs. Furthermore, the smaller aging signature in *Oprm1*-positive MSNs suggests that aging affects subpopulations of MSNs differently.

## 1 Introduction

Aging alters gene expression in the brain in a cell type-specific manner. Single-cell and spatial transcriptomic atlases have mapped these changes across the mouse brain (Ximerakis et al., 2019; Allen et al., 2023; Hahn et al., 2023; Jin et al., 2025; Sun et al., 2025). These studies have highlighted changes in glial populations and in regions such as the hypothalamus. In the striatum, recent work has identified age-related changes in regionally enriched astrocytes (Linker et al., 2025). In the human striatum, a recent single-nucleus study reported that aging affected gene expression most strongly in projection neurons, particularly medium spiny neurons (Burger et al., 2026). A spatial single-nucleus study of the human striatum further reported greater age-related transcriptional change in dorsal zones (Kraft et al., 2026). How aging affects gene expression across the major neuronal populations of the mouse striatum remains less well characterized.

Medium spiny neurons (MSNs) account for most striatal neurons and participate in circuits involved in movement, motivation, reward, and addiction. They receive dopaminergic input from the midbrain, and their two major populations, defined by expression of D1 or D2 dopamine receptors, make distinct contributions to striatal output (Gerfen and Surmeier, 2011). MSN gene expression also varies across striatal subregions and compartments. For example, expression of the μ-opioid receptor gene *Oprm1* is enriched in striosomes, also known as patches (Crittenden and Graybiel, 2011). In dissociated ventral striatal samples, the relative contributions of the nucleus accumbens and olfactory tubercle can vary among dissections. Differences in the striatal subregions collected from adult and aged mice could therefore contribute to apparent age effects, even within the same MSN population.

The mouse brain aging atlas of Jin et al. (2025) profiled approximately 1.2 million cells from 16 brain regions in adult and aged mice, allowing comparisons across neuronal populations within a common dataset. Cells collected from the same animal share biological and technical sources of variation. Summing expression counts within each cell group for each animal, an approach known as pseudobulk analysis, allows age-associated changes to be tested with the animal as the biological replicate (Squair et al., 2021; Zimmerman et al., 2021). This approach complements the original cell-level analysis. Independent single-nucleus, bulk, and spatial transcriptomic datasets provide additional opportunities to assess whether age-associated changes recur across studies and methods.

Here, we reanalyzed the mouse brain aging atlas at the animal level to compare gene expression between adult and aged mice in midbrain dopaminergic neurons, striatal MSNs, and prefrontal excitatory neurons. We investigated which age-associated transcriptional changes were shared by D1 and D2 MSNs and how broadly those changes occurred in other neuronal populations.

An age-associated increase in *Irak3* expression emerged from this analysis. *Irak3* encodes IRAK-M, a negative regulator of Toll-like receptor and interleukin-1 receptor signaling characterized primarily in myeloid cells (Kobayashi et al., 2002). We followed up by examining which cell types showed the increase and assessing its reproducibility in independent datasets. Microglia and vascular cells also expressed *Irak3*, and its expression in microglia increased with age. However, our study focuses on neurons. We also used an adult spatial atlas to assess the influence of regional sampling and compared age-associated transcriptional profiles between matched *Oprm1*-positive and *Oprm1*-negative MSNs.

## 2 Materials and Methods

All analyses used public data (Table 1). No new animal experiments were performed.

**Table 1.** Public datasets used in this study.

| Dataset | Method | Animals and ages | Accession | Used for |
|---|---|---|---|---|
| Jin et al. (2025) | Single-cell RNA sequencing (10x Genomics v3) | 108 mice: 64 adult (about 2 months), 44 aged (about 18 months), both sexes | Allen Brain Cell Atlas, Zeng-Aging-Mouse-10Xv3 | Discovery |
| Yao et al. (2023) | MERFISH, 500 genes | 1 adult male mouse, 59 sections; about 4.3 million cells, of which about 3.7 million with a cell-type label and an anatomical annotation were used | Allen Brain Cell Atlas, MERFISH-C57BL6J-638850 | Position of cell types |
| Allen et al. (2023) | Single-nucleus RNA sequencing | 2 mice at 4 weeks, 2 at 90 weeks, female; 8 libraries | GEO GSE207848 | Replication |
| Hahn et al. (2023) | Bulk RNA sequencing, 15 regions | 3 to 28 months, both sexes; 58 caudate putamen samples | GEO GSE212336 | Replication |
| Hahn et al. (2023) | Visium | 6 mice, 3 ages | GEO GSE212903 | Tissue sections |
| Allen et al. (2023) | MERFISH, 416-gene panel (374 genes in the released file) | 12 female mice at 4, 24 and 90 weeks | CELLxGENE collection | Tissue sections |
| Sun et al. (2025) | MERFISH, 300 genes | 20 mice, 3.4 to 34.5 months | Zenodo 13883177 | Tissue sections |
| Wang et al. (2025) | Visium | 24 C57BL/6JN mice at 11, 57 to 58 and 125 to 127 weeks, both sexes; 44 sections | GEO GSE233983 | Tissue sections |

### 2.1 Datasets

The discovery dataset contains 1,162,565 cells from 16 dissected regions. Cells were collected either after sorting of neurons from Snap25-IRES2-Cre;Ai14 mice (376,796 cells) or without enrichment (785,769 cells). We used the cell-type labels of the atlas (cluster, supertype and subclass), which follow the whole mouse brain taxonomy of Yao et al. (2023). D1 and D2 MSNs correspond to the subclasses STR D1 Gaba and STR D2 Gaba. All adult animals except one had already been profiled for the earlier whole-brain atlas of adult mice. Adult and aged libraries were prepared on different days (see 2.7).

According to the original report, the adult mice were euthanized at postnatal day 53 to 69 and the aged mice at day 540 to 553, all on a C57BL/6J background (adult: 31 females and 33 males; aged: 20 females and 24 males). Libraries were prepared with 10x Genomics Chromium v3 chemistry, sequenced on an Illumina NovaSeq 6000 and aligned to the mm10 genome (GENCODE vM23) with Cell Ranger 6.0.0, with intronic reads included. The released metadata list 287 libraries, of which 15 aged libraries are labeled v3.1. We used the released matrix of raw counts and the released cell metadata (animal, sex, age, dissected region, library, collection method and cell-type labels), and applied no further filtering of cells.

### 2.2 Animal-level differential expression

Raw counts were summed per animal for each cell group. The groups were dopaminergic neurons of the ventral tegmental area and substantia nigra, D1 and D2 MSNs of the ventral and dorsal striatum (separately and combined), and excitatory neurons of the prefrontal cortex (prelimbic, infralimbic and orbital areas). Animals with fewer than 20 cells in a group were excluded. Genes were retained when they had at least 10 counts in at least as many animals as the smaller age group.

Summing counts per animal is considered a pseudobulk analysis. It is the recommended approach for comparing conditions in single-cell data when each group contains several animals, because it keeps the animal as the unit of analysis (Squair et al., 2021; Murphy and Skene, 2022; Heumos et al., 2023). It is widely used in recent single-cell and single-nucleus studies of the brain, with DESeq2 or PyDESeq2 as the test (for example Omar et al., 2025; El-Ghazawi et al., 2026).

A cell group was defined by the dissected region together with the subclass label of the atlas. Dopaminergic neurons were the cells of subclasses ending in "Dopa" in the dissection of the ventral tegmental area and substantia nigra. MSNs were the cells of the subclasses STR D1 Gaba and STR D2 Gaba in the ventral and dorsal striatum dissections. Prefrontal excitatory neurons were the cells of subclasses ending in "CTX Glut" in the prefrontal dissection.

Aged and adult animals were compared with PyDESeq2 (Love et al., 2014; Muzellec et al., 2023), run with its default settings: size factors by the median-of-ratios method, shrunken dispersion estimates, a Wald test for the age coefficient, replacement of count outliers flagged by Cook’s distance, and independent filtering. Fold changes are given as aged relative to adult and were not shrunken. The design was sex + age when both sexes were present in both age groups and at least 6 animals were available, and age alone otherwise. Genes with a Benjamini-Hochberg adjusted p value below 0.05 were considered significant. The analysis was repeated separately for the two collection methods. Genes that were significant in the full analysis and changed in the same direction with an unadjusted p value below 0.05 in each collection method were considered consistent across collection methods.

Gene-set enrichment was tested with preranked GSEA in GSEApy (Subramanian et al., 2005; Fang et al., 2023), ranking genes by the Wald statistic. The libraries were MSigDB Hallmark 2020 (Liberzon et al., 2015), KEGG 2019 Mouse, Reactome 2022 and GO Biological Process 2023, with gene sets of 15 to 500 genes and 1,000 permutations. The age effects in D1 and D2 MSNs were compared over the genes significant in either cell type, by the proportion of genes with the same direction and by the Spearman correlation of the log2 fold changes. The results were also compared with the age-associated genes listed at the subclass level by Jin et al. (2025) (their Supplementary Table 3), both for the same cell types and for any cell type.

### 2.3 Specificity across neuronal types

Counts were summed for every combination of region, cell type and animal with at least 20 cells. Five adult mice contributed fewer than 20 cells in total and were therefore not represented, so that 103 of the 108 mice (59 adult and 44 aged) entered this analysis. Groups with at least 2 animals per age and at least 300 cells were kept, which gave 328 groups, 201 of them neuronal. Expression was given as log2 of counts per million plus one, and the age effect as the difference between the means of aged and adult animals.

A gene was classified as a strong striatal aging gene when four conditions were met in both D1 and D2 MSNs of the ventral striatum: the mean change was at least 1.5-fold, the direction was the same in both cell types, the values of adult and aged animals did not overlap, and expression reached at least 2 counts per million at one age. In addition, the gene had to be significant in the DESeq2 analysis of D1 and D2 MSNs combined.

For each strong gene, we determined the proportion of 187 neuronal groups from the 12 non-striatal regions in which the gene changed in the same direction by at least half the striatal effect. Genes with a proportion of at most 5% were classified as striatum-specific, and genes with a proportion of at least 50% as widespread. As a control, the criteria were applied to every other division of the 10 ventral striatal animals into two groups of five (250 relabelings; the true labeling and its mirror image were excluded).

*Irak3* expression was also summarized per animal for every cell type of the striatal dissections and for 17 neuronal groups linked to brain aging. Groups were compared with Mann-Whitney tests on the per-animal values.

To determine whether other genes showed the same pattern of change as *Irak3*, we screened all 32,285 genes of the discovery dataset for a low-to-high expression pattern, that is, low expression in adult MSNs and substantially higher expression in aged MSNs. A gene qualified when four stringent criteria were met in both D1 and D2 MSNs of the ventral striatum: the mean of the adult animals was at most 1.5 CPM, the mean of the aged animals was at least 4 CPM, the aged mean was at least 3 times the adult mean after 0.5 CPM had been added to both, and the values of adult and aged animals did not overlap. Less stringent criteria were also applied (adult mean at most 2 CPM, aged mean at least 3 CPM, and no overlap). *Irak3* expression was then compared between adult and aged animals in every neuronal group that had at least 2 animals per age, without a minimum number of cells (222 groups). The stringent criteria were also applied to *Irak3* in every cell group of the discovery dataset with at least 2 animals per age, using the means of the adult and aged animals of each group (363 groups: 222 neuronal groups and 141 groups of glial, vascular, and other non-neuronal cells).

To characterize the pathway in which IRAK-M acts, we summarized the expression of genes encoding Toll-like receptors, interleukin-1 receptors, adaptors, kinases, NF-κB subunits, and other negative regulators in MSNs and in microglia of the ventral striatum (pooled CPM per cell type and age). The age effects of these genes in MSNs were taken from the animal-level analysis of D1 and D2 MSNs combined.

### 2.4 Replication in independent datasets

The replication datasets were selected because they differ in method from the discovery dataset. Single-nucleus RNA sequencing avoids the dissociation of whole cells while still allowing MSNs to be identified. Bulk RNA sequencing requires no dissociation and covers many ages and regions. Tissue sections preserve the position of the cells and, in the larger dataset, include both sexes. A finding that is consistent across all three approaches is unlikely to be an artifact of a single method.

#### Single nuclei

Nuclei of Allen et al. (2023) with at least 800 genes, at least 1,000 counts, and less than 5% mitochondrial counts were retained. Counts were normalized to 10,000 per nucleus and log-transformed in Scanpy. The 2,000 most variable genes and 30 principal components were then used for mini-batch k-means clustering in scikit-learn (40 clusters). MSN clusters were defined as those in which more than 60% of nuclei expressed at least 4 of 6 markers (*Ppp1r1b*, *Rarb*, *Rgs9*, *Pde10a*, *Gpr88*, and *Bcl11b*), fewer than 25% expressed *Slc17a7*, and more than 50% expressed *Gad1* or *Gad2*. Counts were summed per library. The difference between old and young libraries was compared with the effect in the discovery dataset by the proportion of genes with the same direction and by Spearman correlation.

#### Bulk tissue

In the data of Hahn et al. (2023), the published count table was converted to log2 of counts per million plus one, and each gene was correlated with age in months within a region (Spearman). The age effect was the mean at 21 months or older minus the mean at the youngest age. To determine when the increase in *Irak3* expression begins, its level at each later age was compared with that at the youngest age (3 months) with Mann-Whitney tests.

#### Tissue sections

In the datasets obtained with multiplexed error-robust fluorescence in situ hybridization (MERFISH), cells annotated as MSNs in the striatum were summed per mouse. Genes of the striatal aging signature that were present on each panel were compared between ages (Allen et al., 2023) (90 versus 24 weeks) or correlated with age across mice (Sun et al., 2025). In the Visium datasets, spots with at least 500 counts were assigned to regions with marker-gene scores. Striatal spots were those with the highest score for *Ppp1r1b*, *Penk*, *Tac1*, *Adora2a*, *Gpr88*, *Rgs9*, *Pde10a*, *Rarb*, *Drd1*, and *Drd2*. Sections of the same mouse were pooled, *Irak3* expression was calculated as counts per million of the pooled spots of a region, and it was compared between ages with a Mann-Whitney test on the per-mouse values.

### 2.5 Spatial atlas and mapping of cells

The adult spatial atlas (Yao et al., 2023) contains 217,120 D1 and D2 MSNs with registered positions. To describe variation within a neuronal type, each cell of the discovery dataset received an aging score: the mean standardized expression of the genes that increase with age minus that of the genes that decrease, computed within animal and cluster and adjusted for sequencing depth, number of detected genes, and the proportions of *Malat1* and mitochondrial counts. Genes on the spatial panel were weighted by their correlation with this score in adult animals (141 genes with an absolute correlation of at least 0.05). Atlas cells were scored with these weights within supertype. Spatial structure was tested by correlating the score of each cell with the mean score of its 6 nearest neighbors of the same supertype in the same section. The null distribution was obtained from 200 permutations of the weights across panel genes.

Each ventral striatal MSN of the discovery dataset was then mapped to the atlas. For each cell, we identified the 15 most similar atlas cells of the same supertype by cosine similarity on 286 shared genes. Expression was standardized within supertype in the atlas and within supertype and age group in the discovery dataset. The reference cells were MSNs in nucleus accumbens, olfactory tubercle and the adjacent caudate putamen. The predicted structure was the most frequent structure among the 15 neighbors, and the predicted position was the mean position of the 5 nearest. Placement was checked in two ways: by predicting atlas cells of one section from all other sections, and by holding out 20% of the shared genes and comparing them between each cell and its atlas neighbors.

These steps were performed with custom Python scripts that follow established methods. The aging score is a gene-set score of the kind introduced for single-cell data by Tirosh et al. (2016). Placing dissociated cells on a spatial reference by their nearest neighbors in expression space follows the logic of established mapping methods (Stuart et al., 2019; Biancalani et al., 2021). We used a simple nearest-neighbor rule within supertype, so that every step can be inspected.

To test whether sampling of striatal zones could explain the age effect, we compared adult and aged animals for the proportion of each MSN supertype, the predicted structures, and an anatomy score built from the 72 panel genes that best separate accumbens from tubercle cells in the atlas. Cells were split into thirds of this score within supertype, and the age effect was computed again within each third.

### 2.6 *Oprm1* comparisons

These analyses used MSNs assigned to the nucleus accumbens or caudate putamen. Each *Oprm1*-positive cell (at least one read) was matched to one *Oprm1*-negative cell of the same animal and cluster with total counts within 10%. These counts were summed per animal and group. The strength of the aging signature was the mean shift of the signature genes in the direction of aging, in log2 counts per million, between each aged animal and the adult mean of the same group. A second comparison contrasted patch-like and matrix-like cells defined without *Oprm1* (*Pdyn*, *Kremen1*, *Sema5b*, and *Lypd1* versus *Calb1*, *Epha4*, and *Id4*; top versus bottom third within animal and cluster). The same comparisons were performed in the nuclei of Allen et al. (2023). Groups were compared with paired t tests across animals or libraries. The library-level comparisons were exploratory because libraries from the same animal are not independent biological replicates.

### 2.7 Consistency across processing days

The processing day of each library was taken from the date in its library label. This date marks the day on which the animal was euthanized, the tissue was dissected, and the library was prepared. As a consistency check, *Irak3* expression and a signature score were examined for each animal and collection method in order of processing day. The age effect was also tested separately in the two collection methods, and a model with sex, collection method, and age was fitted to the animal-by-method samples. The ventral striatum was also compared with the dorsal striatum, which was obtained from other animals on other days. The signature score was the mean log2(CPM + 1) of the genes that increased with age minus that of the genes that decreased.

### 2.8 Statistics and software

The animal was the biological unit of replication. For the single-nucleus dataset, analyses were performed at the library level, with two libraries per animal. Tests were two-sided, and p values below 0.05 were considered significant. P values of the genome-wide tests were adjusted with the Benjamini-Hochberg method; the secondary analyses were exploratory and were not corrected for multiple testing. Expression is given as counts per million (CPM). Analyses were run in Python 3.15.2 with Scanpy 1.12.5 (Wolf et al., 2018), AnnData 0.13.4 (Virshup et al., 2023), PyDESeq2 0.5.4, GSEApy 1.3.2, NumPy 2.5.4, pandas 3.1.1, SciPy 1.18.1 (Virtanen et al., 2020), scikit-learn 1.9.1 and Matplotlib 3.11.2, on the HiPerGator cluster of the University of Florida (8 cores and 128 GB of memory). The discovery matrix was read from disk in backed mode, so that only the cells needed for an analysis were loaded into memory.

Differential expression and gene-set enrichment analyses were performed with these established, published packages, which were used without modification. We did not develop any new statistical method for this study. The other analyses were performed with short custom Python scripts built on NumPy, pandas, and SciPy: the specificity analysis across neuronal groups, the screen for genes with a low-to-high expression pattern, the mapping of cells to the spatial atlas, the *Oprm1* comparisons, and the checks across processing days. All scripts will be made available with the paper.

#### Verification

The animal-level analysis was verified by an independent re-analysis with separately written code, a separately coded repetition of the aggregation of cells per animal, repetition of the test without each animal in turn, repetition with three other statistical tools, and a separate analysis of the count table by two of the authors (S.G. and Q.S.), who had not seen the code or the results of the primary analysis. S.G. and Q.S. also repeated the analysis of the bulk-tissue replication dataset before they had seen the results for that dataset (Supplementary Note 1).

## 3 Results

### Overview of the analysis

The mouse brain aging atlas of Jin et al. (2025) is the largest single-cell survey of the aged mouse brain and reported comparatively few age-associated changes in the neurons of the reward and motor circuits. Because these neurons are central to motivation, movement, and addiction, we studied whether an animal-level analysis, which complements the original cell-level analysis, would identify additional changes in midbrain dopaminergic neurons, striatal MSNs, and prefrontal excitatory neurons (Section 3.1).

For our analyses we followed a sequence in which each result motivated the next (Figure 1). The animal-level analysis identified an extensive aging signature in MSNs, and we next determined which part of this signature was specific to MSNs rather than shared among aging neurons. This initial comparison identified *Irak3*, which ranked first and was expressed at very low levels in other neurons (Section 3.2). We then examined whether the signature followed age across the processing days of the atlas and whether it replicated in independent datasets based on single nuclei, bulk tissue, and tissue sections (Section 3.3). Because MSN gene expression varies with anatomical position, we tested whether adult and aged samples differed in the striatal zones sampled (Section 3.4) and estimated where in the striatum *Irak3* expression increased (Section 3.5). Finally, because *Oprm1* expression is enriched in striosomes and the μ-opioid receptor is the principal target of opioids, we compared the aging signature between *Oprm1*-positive and *Oprm1*-negative MSNs (Section 3.6).

**Figure 1.**
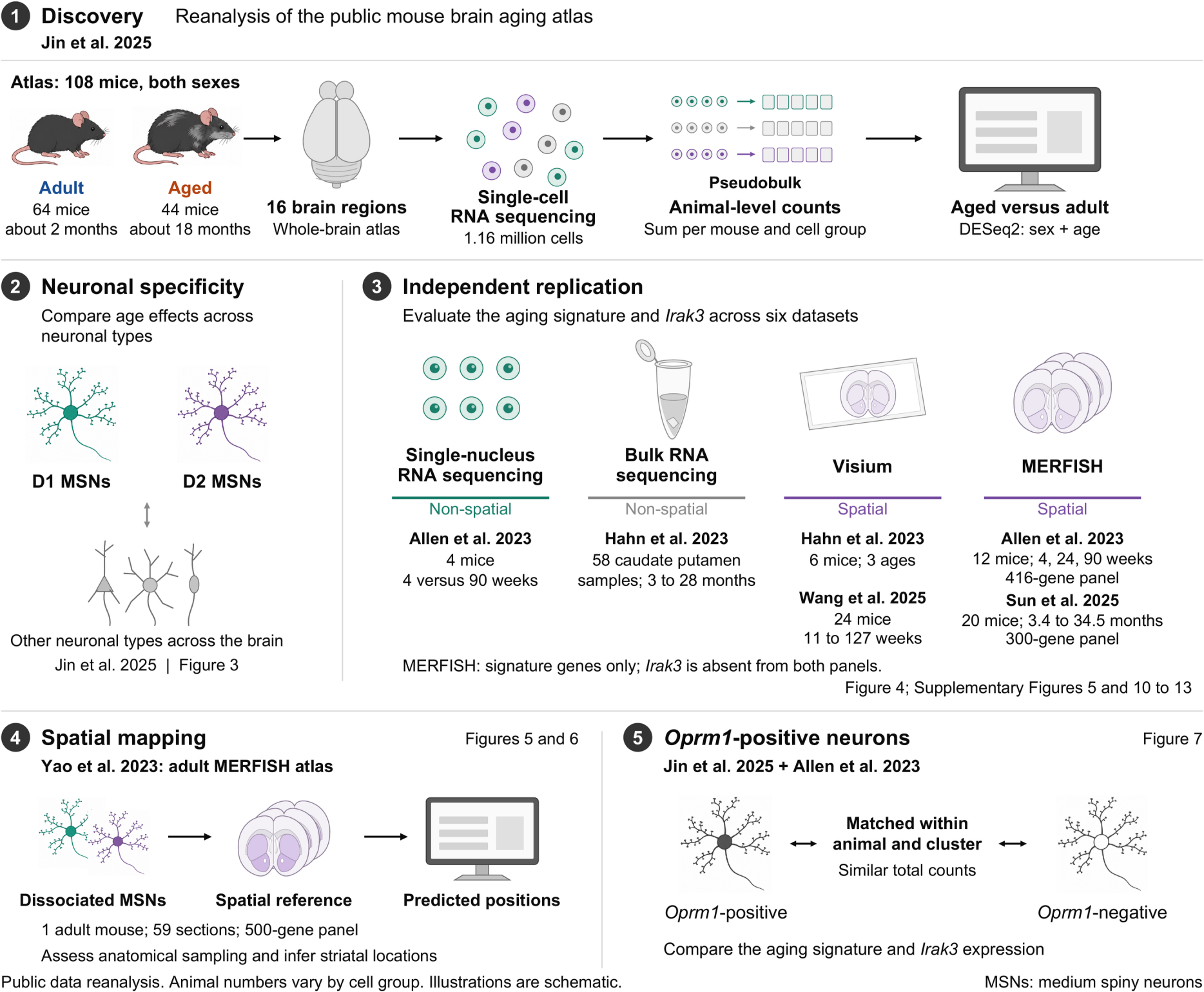
Overview of the analysis and the public datasets. The five steps of the analysis are numbered in the order in which they were carried out. **1.** Discovery: the public single-cell atlas of the aging mouse brain was reanalyzed at the level of the animal. Counts were summed per mouse and cell group, and aged and adult mice were compared. **2.** The age effects in D1 and D2 MSNs were compared with those in the other neuronal types of the brain. **3.** The aging signature and *Irak3* were evaluated in six independent datasets obtained with single-nucleus RNA sequencing, bulk RNA sequencing, and two spatial methods (Visium and MERFISH). *Irak3* is not on the gene panels of the two MERFISH datasets. **4.** MSNs were mapped to an adult spatial atlas to predict their position in the striatum. **5.** *Oprm1*-positive MSNs were compared with matched *Oprm1*-negative MSNs. The labels next to the steps give the figures that show the results. Details of the datasets are given in Table 1.

### 3.1 D1 and D2 medium spiny neurons share an extensive aging signature

The discovery dataset consists of single-cell RNA sequencing of dissociated cells and does not contain positional information. Because cells from the same animal are not independent observations, counts were aggregated by animal and the age groups were compared at the animal level, which is considered a conservative approach. In this analysis, the ventral striatum showed the most robust age effect among the neuronal groups examined (Figure 2a–c). In D1 MSNs, 1,310 genes differed between aged and adult animals (715 higher and 595 lower in aged animals; 5 animals per age). In D2 MSNs, 897 genes differed (500 higher and 397 lower). Of these, 593 and 403 genes, respectively, were robust, defined as a change in the same direction with p < 0.05 in each of the two collection methods.

**Figure 2.**
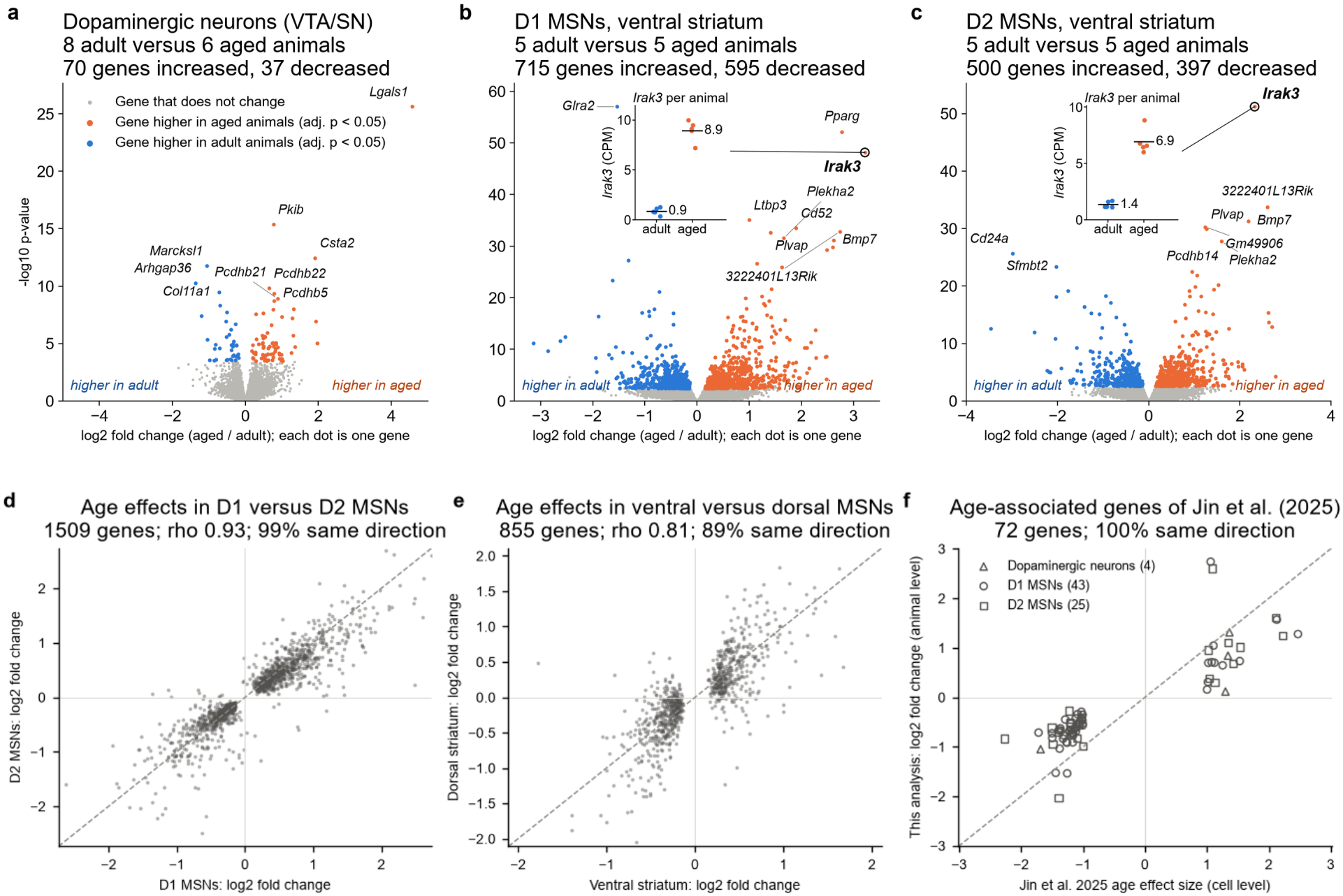
Animal-level reanalysis identifies an extensive, shared aging signature in D1 and D2 medium spiny neurons of the striatum. **a–c.** Aged (18 months) versus adult (2 months) mice, tested at the animal level with DESeq2 (design: sex + age). Each dot represents one gene. **a.** Dopaminergic neurons of the ventral tegmental area and substantia nigra. **b.** D1 medium spiny neurons (MSNs) of the ventral striatum. **c.** D2 MSNs of the ventral striatum. Orange, genes with higher expression in aged animals; blue, genes with higher expression in adult animals (adjusted p < 0.05); gray, genes that do not change. The nine top-ranked genes are labeled and *Irak3* is circled. Insets in **b** and **c**, *Irak3* expression in each adult and aged animal (counts per million; bar and number, mean). **d.** D1 versus D2 MSNs of the ventral striatum: 1,509 genes, Spearman 0.93, 99% in the same direction. **e.** Ventral versus dorsal striatum: 855 genes, Spearman 0.81, 89% in the same direction. **f.** The 72 age-associated genes reported by Jin et al. (2025) for the same cell types versus the animal-level effect in the present analysis; all 72 change in the same direction.

The age effects in the two cell types were highly concordant. Among 1,509 genes that were significant in either cell type, 99% changed in the same direction, and the effect sizes were strongly correlated (Spearman 0.93; Figure 2d). The age effects in dorsal striatal MSNs agreed with those in ventral striatal MSNs (855 genes, 89% in the same direction, Spearman 0.81; Figure 2e), although few dorsal cells were available (355 D1 and 395 D2 cells).

Dopaminergic neurons showed 107 age-associated genes (8 adult and 6 aged animals), and prefrontal excitatory neurons showed 219 (2 adult and 4 aged animals). Because these groups differ in the number of cells and animals, the gene counts cannot be interpreted as a ranking of vulnerability.

The animal-level results were consistent with the published cell-level results. Jin et al. (2025) listed 72 age-associated genes for these cell types, and all 72 changed in the same direction in the present analysis (Figure 2f). The animal-level analysis also identified additional genes: of the 1,310 genes in D1 MSNs, 1,051 were absent from the published lists for any cell type, and 416 of those were robust across collection methods. This difference largely reflects the criteria used. The published lists required approximately a 2-fold change, and 870 of the 1,051 additional genes changed less than 2-fold. The remaining 181 genes, including *Irak3*, were low-abundance transcripts, which may not reach the effect-size threshold of the cell-level model used by Jin et al. (2025). Gene sets for cytoplasmic translation were enriched among genes with higher expression in aged MSNs and dopaminergic neurons, whereas gene sets for axon development and synapse assembly were enriched among genes with lower expression in aged MSNs (Supplementary Figures 1 to 3).

### 3.2 A small set of age-associated genes is specific to MSNs, with *Irak3* ranked first

Many genes change with age across neuronal types, so the number of age-associated genes alone does not indicate which changes are specific to a given cell type. We therefore compared the age effect of each gene across 201 neuronal groups. A total of 112 genes met the criteria for a strong striatal aging gene (89 higher and 23 lower in aged animals). When the age labels were reassigned in every other possible way, the same criteria yielded a median of 0 genes and at most 8 (Figure 3b).

**Figure 3.**
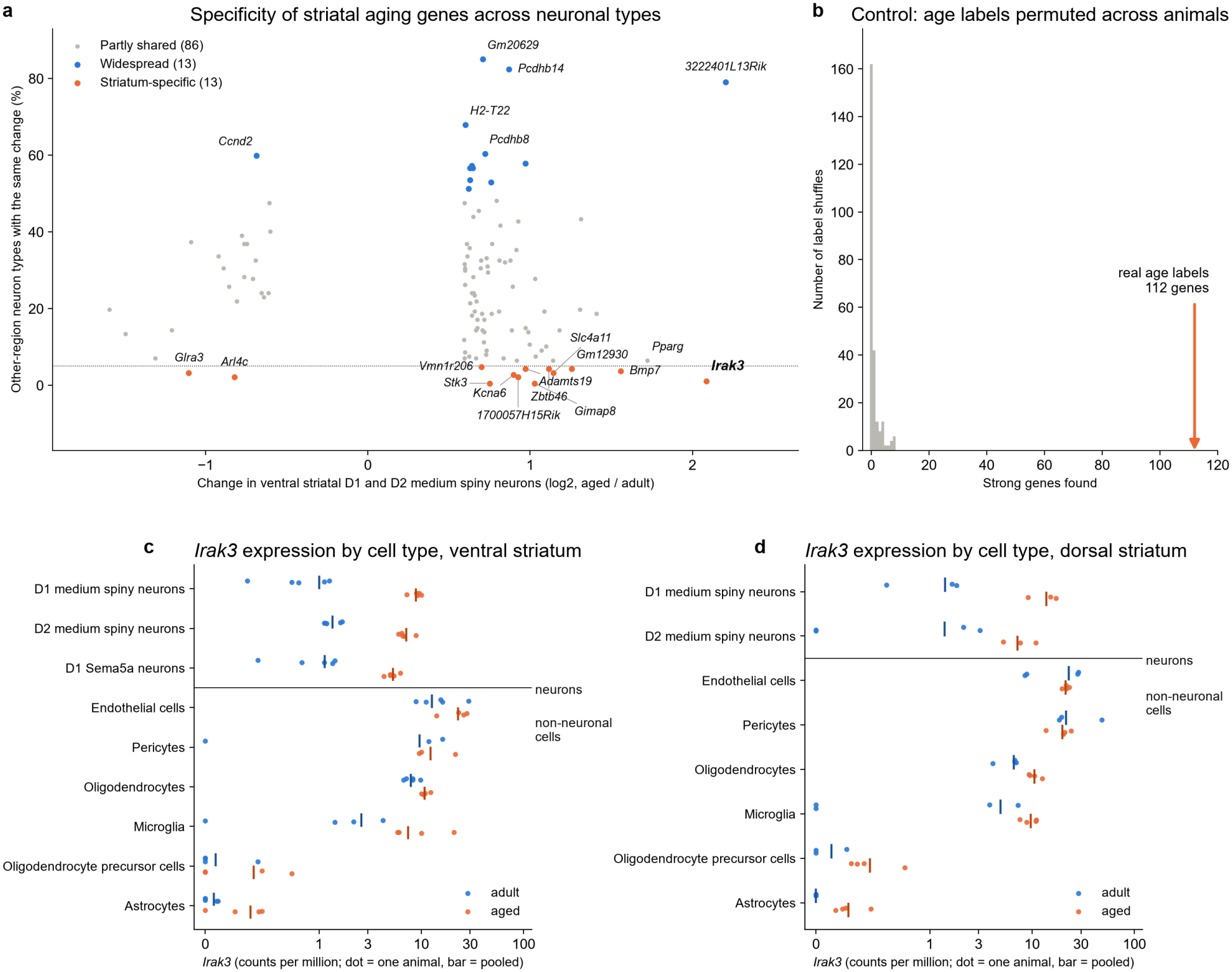
A small set of age-associated genes is specific to striatal medium spiny neurons, with *Irak3* ranked first. **a.** The 112 strong aging genes of ventral striatal MSNs. x axis, change in ventral striatal MSNs. y axis, proportion of neuronal types from other brain regions that show the same change. Orange, striatum-specific (at most 5% of other neuronal types; 13 genes). Blue, widespread (at least 50%; 13 genes). Gray, partly shared (86 genes). All striatum-specific genes and the six most widespread genes are named. *Pparg* is also named; it did not replicate in other datasets. **b.** Control in which the age labels were reassigned across animals in all 250 other possible ways: a median of 0 strong genes and a maximum of 8, compared with 112 with the true labels (orange arrow). **c and d.** *Irak3* expression in every cell type of the ventral (**c**) and dorsal (**d**) striatum samples. Dot, one animal; bar, pooled value; blue, adult; orange, aged.

Most of the strong genes were shared with other neurons. Thirteen changed in at least half of the 187 neuronal groups from other regions, including *3222401L13Rik* and several clustered protocadherin genes. Thirteen were specific to striatal MSNs, changing in at most 5% of the other neuronal groups (Figure 3a). Of these, eleven increased with age (*Irak3*, *Bmp7*, *Gm12930*, *Slc4a11*, *Zbtb46*, *Gimap8*, *Adamts19*, *Kcna6*, *Stk3*, *Vmn1r206*, and *1700057H15Rik*) and two decreased (*Glra3* and *Arl4c*). Twelve of the 13 also changed in MSNs from the dorsal striatum or pallidum dissections (Supplementary Figure 4).

*Irak3* was the top-ranked MSN-specific gene. The expression of *Irak3* increased 9.3-fold in D1 MSNs (adjusted p = 4 x 10^-45; third of 17,835 genes) and 5.0-fold in D2 MSNs (adjusted p = 1 x 10^-47; first of 17,146 genes). When D1 and D2 MSNs were analyzed together, *Irak3* ranked first of 19,216 genes. In D1 MSNs, expression was 0.4 to 1.3 counts per million (CPM) in the five adult animals and 7.2 to 10.0 CPM in the five aged animals (Figure 2b and c, insets). The increase was observed in both sexes. In D1 MSNs, the two aged females had 7.2 and 9.1 CPM and the three aged males 8.9 to 10.0 CPM; in D2 MSNs, the aged females had 6.0 and 6.6 CPM and the aged males 6.4 to 8.8 CPM, compared with 1.1 to 1.7 CPM in the adult animals. Dorsal striatal MSNs showed a similar increase (Figure 3d). *Irak3* is not among the age-associated genes listed by Jin et al. (2025) for any cell type.

*Irak3* was also distinctive in the pattern of its change. Most age-associated genes shift from a level of expression that is already present in adult neurons. We therefore screened all 32,285 genes of the single-cell dataset for genes with a low-to-high expression pattern, defined by stringent criteria in both D1 and D2 MSNs: at most 1.5 CPM in adult animals, at least 4 CPM and at least 3-fold higher expression in aged animals, and no overlap between the age groups. *Irak3* was the only gene that met these criteria (Supplementary Figure 5a). Less stringent criteria yielded 11 genes, including *Irak3*, *Bmp7*, and *Ifi27*. No gene met the opposite criteria, that is, high expression in adult and low expression in aged MSNs.

Among neurons, the increase was specific to MSNs. In 13 other neuronal groups, including dopaminergic, serotonergic, hippocampal, entorhinal, prefrontal, and hypothalamic neurons, *Irak3* expression remained at or below approximately 1 CPM at both ages (Supplementary Table 1). Striatal cholinergic interneurons yielded 0 *Irak3* reads in 57 adult cells and 2 reads in 79 aged cells. The same pattern was observed when every neuronal group of the dataset was examined. Among 222 neuronal groups with at least 2 animals per age, the eight largest increases all occurred in striatal MSN groups (D1, D2, and D1 Sema5a MSNs from the ventral striatum, dorsal striatum, and pallidum dissections; 0.5 to 1.7 CPM in adult and 4.8 to 13.8 CPM in aged animals; Supplementary Figure 5d). Outside these groups, no group increased by more than approximately 3 CPM. The best-supported of these smaller increases occurred in layer 2/3 neurons of the subicular region (1.4 to 3.4 CPM).

We then applied the stringent criteria to *Irak3* in all 363 cell groups of the discovery dataset (222 neuronal and 141 non-neuronal groups). Six groups met the criteria, and all six were striatal MSN groups. The groups included D1 MSNs from the ventral striatum, dorsal striatum, and pallidum dissections, D2 MSNs from the ventral and dorsal striatum, and D1 Sema5a MSNs from the ventral striatum (Supplementary Table 2). No other neuronal group and no non-neuronal group met the criteria. Under the less stringent criteria, five additional groups qualified: one further MSN group, two groups of layer 2/3 neurons of the entorhinal and subicular regions, which reached approximately 3 CPM in aged animals, and two groups of non-neuronal cells.

The cell-type distribution of the signal argues against widespread ambient RNA contamination, although contamination cannot be excluded. In astrocytes and oligodendrocyte precursor cells from the same striatal samples, *Irak3* remained below 1 CPM at both ages (Figure 3c). *Irak3* expression was not restricted to neurons, however. Endothelial cells, pericytes, and oligodendrocytes expressed *Irak3* at both ages, and its expression in microglia increased with age (2.6 to 7.5 CPM in the ventral striatum; Supplementary Table 2 and Supplementary Figure 6). Within MSNs, *Irak3* expression in aged animals ranged from 4.1 to 17.7 CPM across supertypes, and the distribution of reads was consistent with expression in approximately 40% of the cells (Supplementary Figure 7).

We next examined whether MSNs express the pathway in which IRAK-M acts in immune cells. In the same single-cell data, MSNs expressed relatively low RNA levels of the receptor-proximal components of the pathway. Toll-like receptors 2 and 4 (*Tlr2* and *Tlr4*), the interleukin-1 receptor *Il1r1*, the adaptor *Myd88*, and the kinase *Irak4* were each below 1 CPM in MSNs at both ages, compared with approximately 4 to 90 CPM in microglia from the same samples (Supplementary Figure 5c). The downstream components were expressed in MSNs (*Irak1* approximately 32 CPM, *Irak2* 7 to 11, *Traf6* approximately 19, and *Nfkb1* approximately 55). Apart from *Irak3*, the pathway changed little with age. *Irak2* increased modestly (log2 fold change 0.4), and other negative regulators and NF-κB target genes, such as *Nfkbia* and *Tnfaip3*, did not change (Supplementary Figure 8). The gene set for NF-κB signaling was not enriched among the genes that increased with age (normalized enrichment score -1.2, FDR 0.22). The induction of *Irak3* therefore did not occur as part of a broader inflammatory response of the neuron. However, it should be noted that because low-abundance transcripts are often missed in single-cell RNA sequencing, these data do not show that the upstream pathway is absent from MSNs.

These results were robust in five verification analyses (Supplementary Note 1 and Supplementary Table 3). *Irak3* remained among the three top-ranked genes in both MSN types and remained the only gene that met the stringent criteria, whereas the number of age-associated genes was lower with edgeR and limma-voom than with DESeq2. A separate analysis of the count table by S.G. and Q.S., performed before they had seen the results of the primary analysis, gave almost identical results (Supplementary Note 1).

### 3.3 The signature follows age across processing days and replicates in independent datasets

We first examined whether the day on which the libraries were prepared could account for the age effect, because adult and aged libraries were prepared on different days. The data did not support this explanation. In the ventral striatum, adult and aged processing days alternated between 2019 and 2021, and *Irak3* expression in MSNs followed age across these days (0.9 to 1.3 CPM on the four adult days and 6.9 to 8.6 CPM on the four aged days; Supplementary Figure 9b).

The same was true for the signature as a whole. The two collection methods were processed at different times and in opposite order, and their age effects agreed. Genes that were significant in one collection method changed in the same direction in the other in 73 to 96% of cases, and *Irak3* ranked among the first ten genes in both (Supplementary Figure 9d). When collection method was added to the statistical model, 1,337 of 1,382 MSN aging genes remained significant. The signature was also present in MSNs of the dorsal striatum, which were obtained from other animals on other days (89% of 855 genes in the same direction), including one day on which an adult and an aged animal were processed together (Supplementary Figure 9c). These findings argue against a simple processing-day effect, although age and processing day cannot be fully disentangled in the ventral striatal dataset. We then evaluated the findings in data from other laboratories obtained from single nuclei, bulk tissue, and tissue sections (Figure 4).

**Figure 4.**
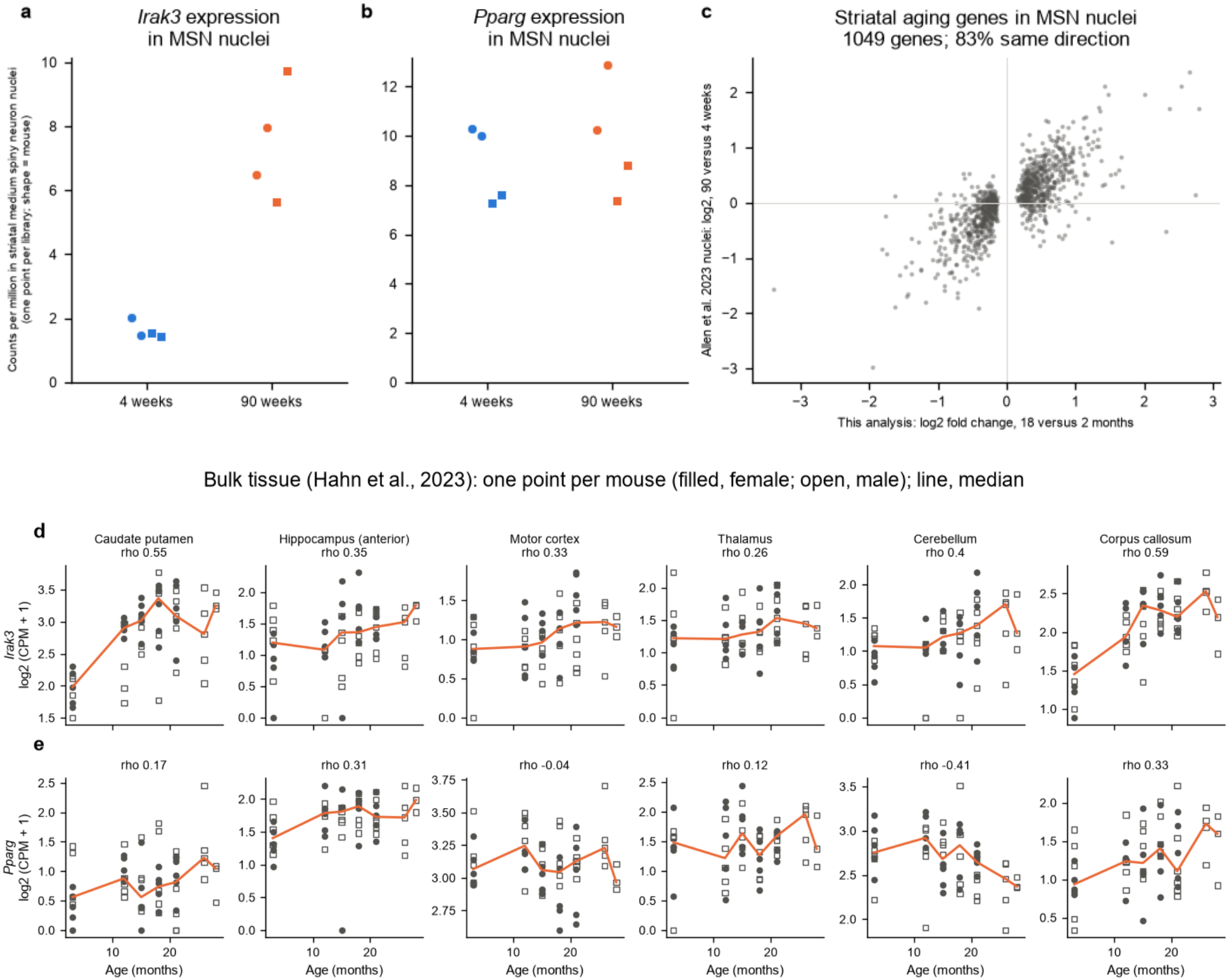
The striatal aging signature and the increase in *Irak3* expression replicate in independent datasets. **a–c.** Single-nucleus data of Allen et al. (2023): female mice aged 4 and 90 weeks, 2 mice per age and 2 libraries per mouse (symbol shape marks the mouse). **a and b.** *Irak3* and *Pparg* in MSN nuclei, one point per library. **c.** The striatal aging genes of this study (1,049 genes) versus the old-versus-young difference in the nuclei: 83% in the same direction (Spearman 0.76). **d and e.** Bulk-tissue data of Hahn et al. (2023): mice from 3 to 28 months, one point per mouse (filled, female; open, male); line, median per age; rho, Spearman correlation with age. **d.** *Irak3*. **e.** *Pparg*.

In MSN nuclei from 4-week-old and 90-week-old mice (Allen et al., 2023) (single-nucleus RNA sequencing, not spatial), 83% of 1,049 striatal aging genes changed in the same direction (Spearman 0.76; Figure 4c), as did 98% of the 99 strong genes. Twelve of the 13 MSN-specific genes changed in the same direction. *Irak3* expression increased from approximately 1.5 to approximately 7.5 CPM, with no overlap between the young and old libraries (Figure 4a).

In bulk tissue (Hahn et al., 2023) (bulk RNA sequencing of dissected regions at seven ages, not spatial), 82% of 1,020 striatal aging genes changed in the same direction in the caudate putamen (Spearman 0.59). *Irak3* expression increased with age in the caudate putamen (Spearman 0.55 with age) and in the corpus callosum (0.59), and to a lesser extent in other regions (Figure 4d). Because this dataset includes seven ages, it also indicates when the increase in gene expression begins. In the caudate putamen (58 samples), *Irak3* expression was 2.9 CPM at 3 months, 5.6 CPM at 12 months (1.9-fold; p = 0.006), 6.9 CPM at 15 months, and 8.2 CPM at 18 months, and it remained between 6.4 and 8.9 CPM up to 28 months (Supplementary Figure 5b). The increase was observed in both sexes. In the motor cortex, *Irak3* expression remained between 0.9 and 1.4 CPM at all ages. In striatal tissue, the increase was therefore evident by middle age and reached a plateau at approximately 18 months. These results for the caudate putamen were reproduced by S.G. and Q.S. before they had seen the results of the primary analysis for this dataset (Supplementary Note 1).

In tissue sections from 24 mice of both sexes (GEO GSE233983; Wang et al., 2025) (spatial transcriptomics, standard Visium), *Irak3* expression in striatal spots was 2.2-fold higher in old than in young mice (1.69 versus 0.78 CPM; p = 0.006) and correlated with age across mice (Spearman 0.51, p = 0.01; Supplementary Figure 10). The change was in the same direction in both sexes. *Irak3* expression also increased in white matter (1.9-fold, p = 0.002) and did not change in the hippocampus. Because each spot contains several cell types, these sections demonstrate an increase in striatal tissue but do not identify the cells that express it.

Two analyses were uninformative or negative, and one gene did not replicate. In a smaller Visium dataset (Hahn et al., 2023), only 0 to 14 *Irak3* reads were detected per striatum (Supplementary Figure 11). In the MERFISH sections of Sun et al. (2025), 22 of the 30 signature genes on the panel followed age in the expected direction, whereas in those of Allen et al. (2023) only 55% of 47 genes did, which is at chance level (Supplementary Figures 12 and 13). *Irak3* was on neither panel. *Pparg*, the second-ranked gene in D1 MSNs, did not change in the nuclei and changed only weakly in bulk tissue (Figure 4b and e), and it was not further investigated.

### 3.4 The signature is not explained by the striatal zones that were sampled

The striatal samples were obtained by microdissection, and no two dissections contain exactly the same tissue. This is relevant because gene expression in neurons of a given type varies with anatomical position. In the adult spatial atlas, an expression axis derived from within-type variation was strongly spatially structured: the score of a neuron correlated with that of its nearest neighbors of the same type (0.62 for D1 and 0.75 for D2 MSNs in the ventral striatum), compared with at most 0.37 for random gene sets (Supplementary Figure 14). The score was high in the nucleus accumbens and medial striatum and low in the olfactory tubercle and lateral striatum. A difference in the composition of striatal zones between adult and aged samples could therefore mimic an age effect.

Three analyses argued against this possibility (Figure 5). First, adult and aged animals had similar proportions of each MSN supertype; the largest differences were 40.4% versus 37.5% for D2_2 and 2.3% versus 3.6% for D2_5 (Figure 5a). Second, the predicted positions of the cells were similar (cells assigned to the nucleus accumbens: 52 to 77% in adult and 58 to 76% in aged animals; Figure 5b). Third, the age effect was of similar magnitude within each zone: when cells were divided into accumbens-like, intermediate, and tubercle-like thirds, the effect was 0.91, 1.01, and 1.06 times that of all cells, with 99 to 100% of genes changing in the same direction (Figure 5d).

**Figure 5.**
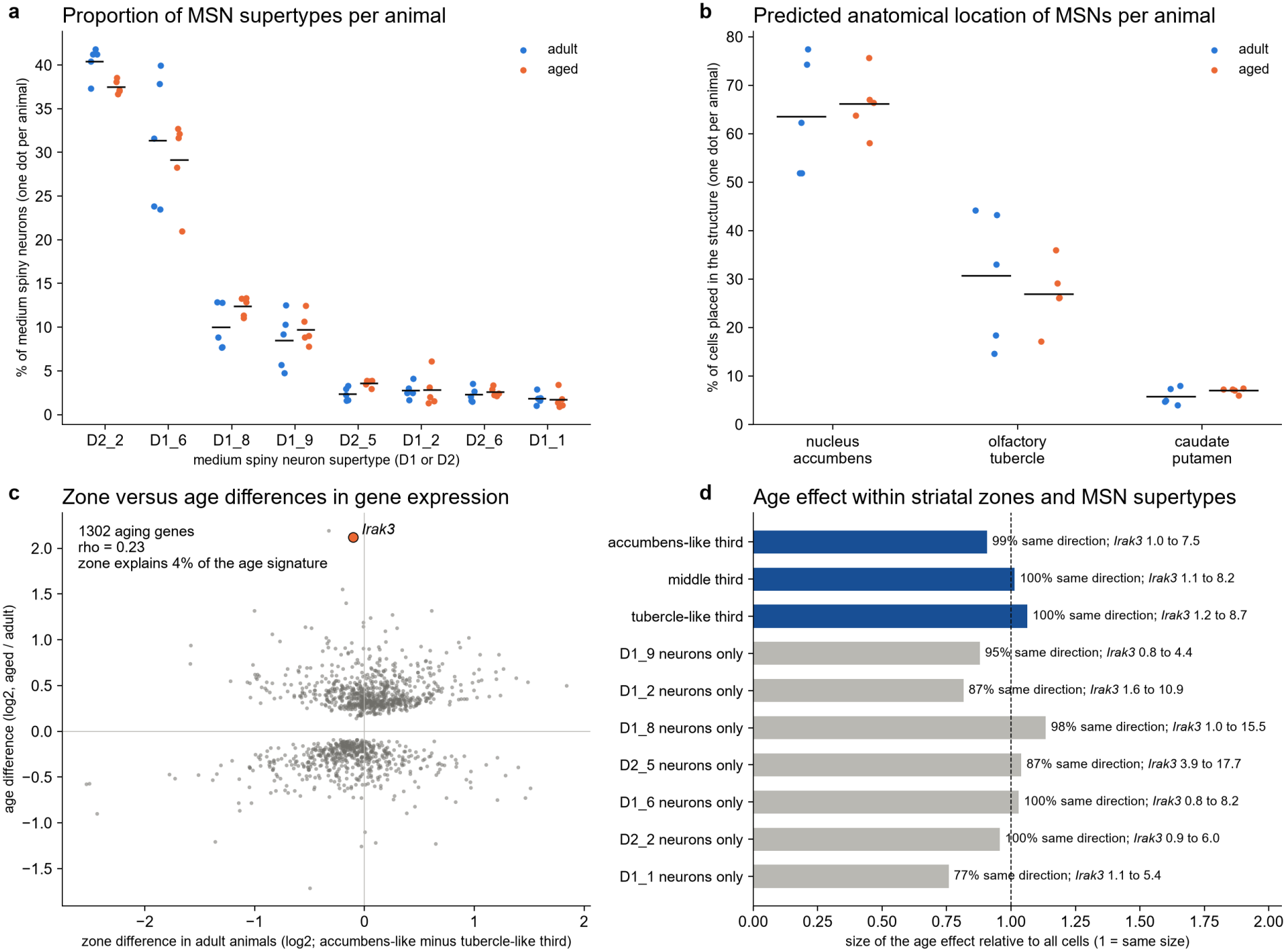
The aging signature is not explained by the part of the striatum that was sampled. **a.** Proportion of each MSN supertype in every animal (ventral striatum samples). **b.** Predicted location of each animal’s neurons after mapping to the adult spatial atlas. Adult and aged animals are similar in **a** and **b**. **c.** For 1,302 aging genes, the difference between accumbens-like and tubercle-like neurons in adult animals (x axis) versus the difference between aged and adult animals (y axis). Zone differences explain 4% of the age signature (Spearman 0.23). **d.** Magnitude of the age effect when only one zone (blue) or one supertype (gray) is analyzed, relative to all cells; a value of 1 indicates the same magnitude. Text, proportion of genes in the same direction, and *Irak3* expression in adult and aged animals (counts per million).

Across 1,302 signature genes, the difference between zones in adult animals explained 4% of the difference between ages (Spearman 0.23; Figure 5c). *Irak3* expression differed by age but not by zone.

### 3.5 *Irak3* expression increases across the striatum, with a predicted lateral bias

Because the single-cell data contain no positional information, they cannot show whether *Irak3* expression increases throughout the striatum or only in part of it. We therefore mapped each cell to the adult spatial atlas (Figure 6a) to estimate where *Irak3* expression increased. The mapping was reliable within the atlas (predicted versus true position, r = 0.78 for distance from the midline and 0.88 for depth; correct structure for 79 to 88% of cells; Figure 6f) and across methods (53 of 57 held-out genes agreed between cells and their atlas neighbors).

**Figure 6.**
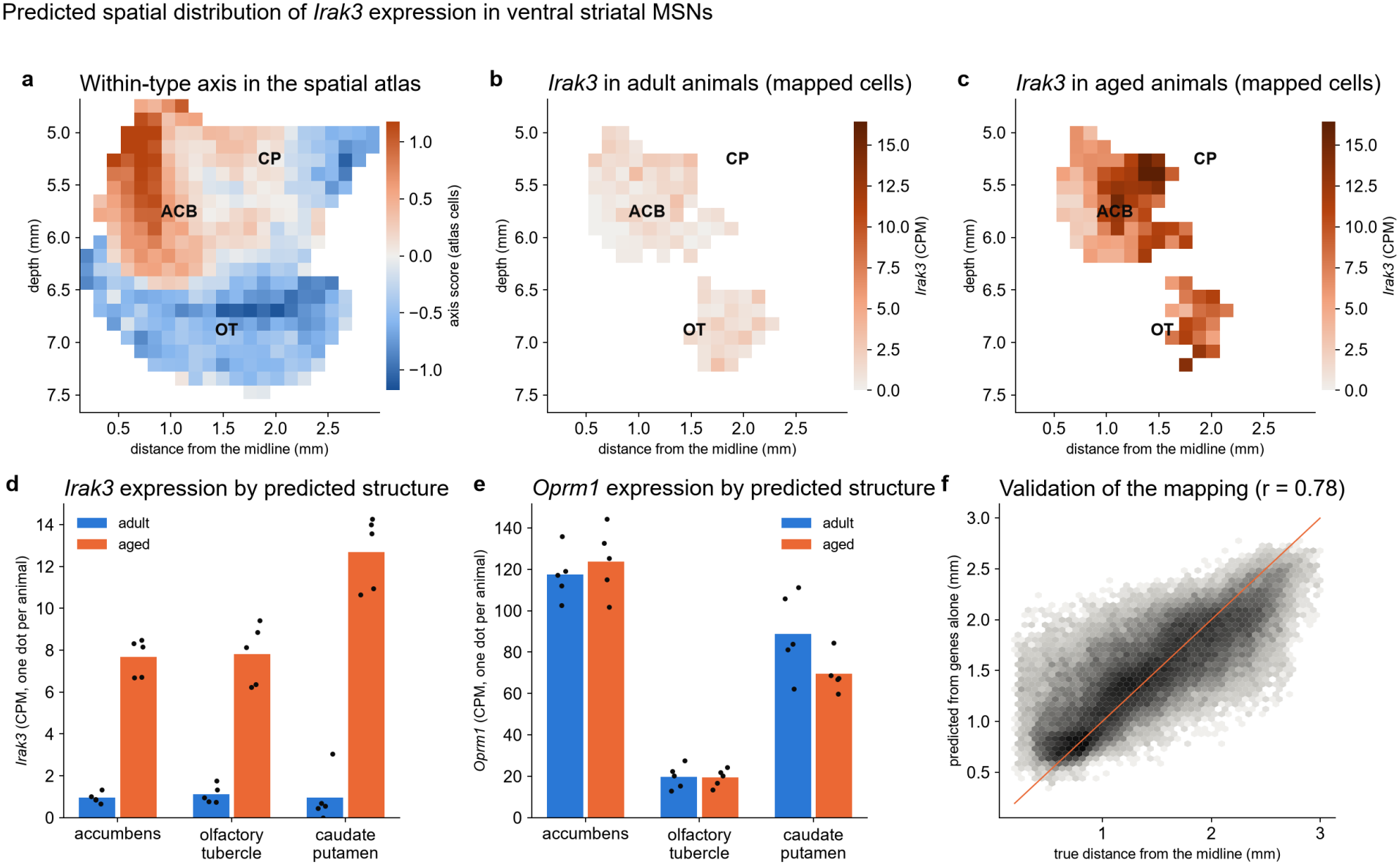
*Irak3* expression increases across the striatum, with a predicted lateral bias. Each MSN from the ventral striatum samples was mapped to the adult mouse spatial atlas by matching it to the 15 most similar atlas cells of the same supertype on 286 shared genes. **a.** Atlas cells: the within-type expression axis, all sections stacked (x axis, distance from the midline; y axis, depth). ACB, nucleus accumbens; OT, olfactory tubercle; CP, caudate putamen. **b and c.** *Irak3* expression in adult and aged animals after mapping. **d.** *Irak3* expression by predicted structure, one dot per animal. **e.** *Oprm1* expression by predicted structure. **f.** Validation of the mapping: atlas cells from a left-out section, true versus predicted distance from the midline (r = 0.78).

*Irak3* expression increased in every structure. In aged animals, it was 7.7 CPM in cells assigned to the nucleus accumbens, 7.8 CPM in the olfactory tubercle, and 12.7 CPM in the ventral caudate putamen, compared with approximately 1 CPM in adults (Figure 6b–d). Within the nucleus accumbens, expression increased from 5.0 CPM in the medial third to 10.2 CPM in the lateral third, and the lateral value exceeded the medial value in all five aged animals.

This gradient is based on predicted positions. It was clear within one supertype (D2_2: 3.5 CPM medial versus 7.7 CPM lateral) and weak or absent within the others. The tissue sections, which contain only the caudal striatum and few *Irak3* reads, showed no difference between medial-like and lateral-like spots. The gradient therefore remains a prediction.

### 3.6 *Oprm1*-positive MSNs show a smaller aging signature and lower *Irak3* expression

The striatum is divided into striosome and matrix compartments, and expression of *Oprm1*, which encodes the μ-opioid receptor, is enriched in striosomes. Because this receptor is the principal target of opioid drugs, we examined whether the aging signature differs between *Oprm1*-positive and *Oprm1*-negative MSNs. Average *Oprm1* expression did not change with age. *Oprm1* was not among the age-associated genes, and its expression was similar in adult and aged animals in every structure (nucleus accumbens 117 and 124 CPM; olfactory tubercle 20 and 19 CPM; Figure 6e).

Within aged animals, however, *Oprm1* expression varied with the degree of aging of individual cells (Figure 7a). After adjustment for the variation explained by position, the tenth of cells with the highest aging score had approximately half the *Oprm1* expression of the tenth with the lowest score (ratio 0.53), compared with a ratio of 0.78 in adult animals (p = 0.0001).

**Figure 7.**
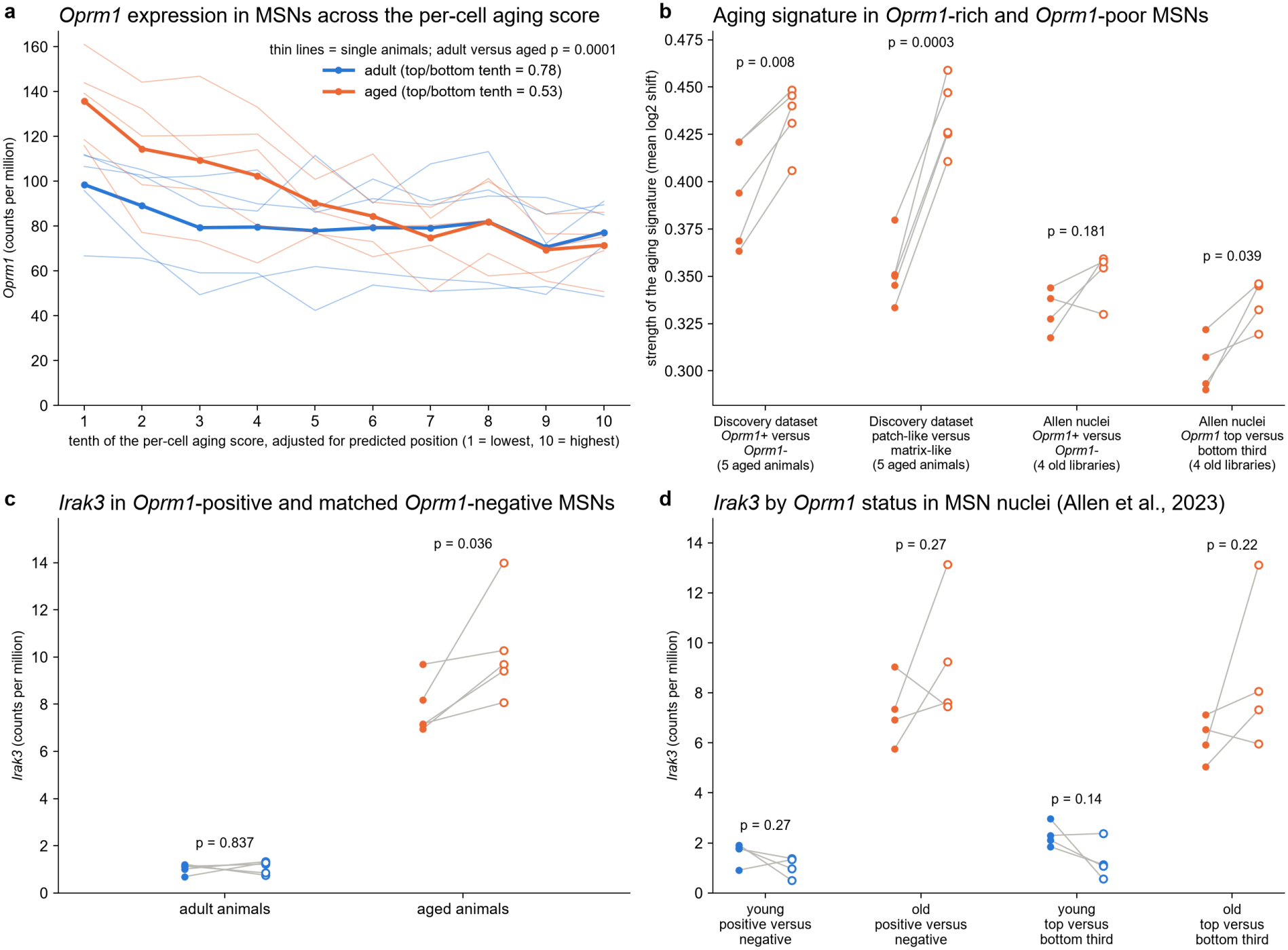
*Oprm1*-positive medium spiny neurons show a smaller aging signature and lower *Irak3* expression. **a.** *Oprm1* expression across tenths of the per-cell aging score after adjustment for the variation explained by predicted position. Thin lines, individual animals; thick lines, means. **b.** Strength of the aging signature in aged animals. Filled, *Oprm1*-rich neurons; open, *Oprm1*-poor neurons; lines connect the same animal or library. From left: *Oprm1*-positive versus matched *Oprm1*-negative cells; patch-like versus matrix-like cells defined without *Oprm1*; and the two *Oprm1* comparisons in the nuclei of Allen et al. (2023). **c.** *Irak3* expression in *Oprm1*-positive and matched *Oprm1*-negative MSNs of adult and aged animals. **d.** The same in the nuclei, one pair per library. p values, paired t tests.

A direct comparison gave the same result. *Oprm1*-positive MSNs showed a smaller aging signature than matched *Oprm1*-negative MSNs of the same animal and cluster (0.394 versus 0.434; p = 0.008; Figure 7b), a difference of approximately 9% that was present in all five aged animals. They also expressed less *Irak3* (7.8 versus 10.3 CPM; p = 0.036; Figure 7c), whereas in adult animals the two groups did not differ (1.0 versus 1.1 CPM). Patch-like cells defined without *Oprm1* showed a 19% smaller signature than matrix-like cells (p = 0.0003).

The nuclei of Allen et al. (2023) showed differences in the same direction, but with two old mice the results were not conclusive. The signature was smaller in *Oprm1*-positive nuclei (0.332 versus 0.350; p = 0.18) and in the third of nuclei with the highest *Oprm1* expression compared with the third with the lowest (0.303 versus 0.336; p = 0.039). *Irak3* expression was lower in *Oprm1*-positive nuclei of old mice (7.3 versus 9.4 CPM; p = 0.27; Figure 7d). The difference between patch-like and matrix-like cells did not replicate in the nuclei.

## 4 Discussion

This study shows that striatal medium spiny neurons (MSNs) undergo extensive, coordinated transcriptomic changes during aging, indicating a prominent neuronal aging signature within the brain’s reward and motor circuitry. Animal-level pseudobulk analysis identified more than a thousand age-associated genes across D1 and D2 MSNs, including many changes that were absent from the published gene list of the original atlas. The leading MSN-selective alteration was a 5- to 9-fold induction of *Irak3*, which encodes the innate immune regulator IRAK-M. Evidence from four datasets supported this increase, spanning single-cell and single-nucleus analyses of MSNs and bulk and spatial transcriptomic analyses of striatal tissue. Within aged animals, *Oprm1*-positive MSNs showed a smaller aging signature and lower *Irak3* expression than matched *Oprm1*-negative MSNs. Together, these findings identify *Irak3* induction as a prominent molecular feature of MSN aging and suggest heterogeneity in the transcriptional response of striatal neuronal subpopulations to age.

### 4.1 Animal-level analysis and replication

The animal-level analysis recovered the direction of all 72 previously reported age-associated effects included in the comparison with Jin et al. (2025). It also identified an extensive additional signature. Of the 1,310 age-associated genes in D1 MSNs, 1,051 were absent from the published age-associated gene lists for any cell type. Aggregating counts by mouse retains the animal as the biological replicate and accounts for dependence among cells from the same animal (Squair et al., 2021; Zimmerman et al., 2021). With the true age labels, 112 genes met the criteria for a strong age association shared by D1 and D2 MSNs. When the age labels were reassigned, the same criteria gave a median of 0 genes and at most 8. Agreement across the two collection methods further supported the signature.

The close agreement between D1 and D2 MSNs indicates that much of the aging response is shared across the two major striatal projection neuron populations. This agrees with single-nucleus data from the human striatum, in which aging affected gene expression most strongly in MSNs and the age effects were highly correlated between MSN subtypes (Burger et al., 2026). Most of the signature also changed in the same direction in independent single-nucleus and bulk caudate putamen data (Allen et al., 2023; Hahn et al., 2023). The increase in *Irak3* was evident in both sexes in D1 and D2 MSNs in the discovery dataset and in striatal tissue in the bulk and larger spatial datasets (Hahn et al., 2023; Wang et al., 2025). The targeted MERFISH comparisons gave mixed support for the broader signature, and neither panel included *Irak3*. Moreover, *Pparg*, which is another highly ranked gene in the discovery analysis, did not show a consistent increase across methods. These differences emphasize that it is critical to evaluate individual genes across independent datasets.

Beyond *Irak3*, gene-set enrichment associated MSN aging with increased expression of genes involved in cytoplasmic translation and reduced expression of genes involved in axon development and synapse assembly. This pattern suggests coordinated changes in the molecular processes supporting protein synthesis and synaptic maintenance. In MSNs of the human striatum, in contrast, gene sets for cytoplasmic translation declined with age (Burger et al., 2026). This difference may reflect the species, the use of nuclei instead of whole cells, or the ages that were compared. Determining how these transcriptional changes affect MSN physiology could help connect the aging signature to changes in striatal circuit function.

### 4.2 *Irak3* expression in medium spiny neurons

*Irak3* emerged as the leading MSN-selective change in the genome-wide analysis. Subsequent screening of 32,285 genes identified it as the only gene meeting stringent criteria for low adult expression and substantially higher expression in aged animals in both ventral striatal MSN populations. Across 222 neuronal groups, the eight largest increases all occurred in MSN groups. Among all 363 cell groups examined, only MSN groups met the stringent criteria for this expression pattern (Supplementary Table 2). Under less stringent criteria, two groups of layer 2/3 neurons of the entorhinal and subicular regions also qualified, with small increases. Several non-neuronal populations also expressed *Irak3*, and its increase in microglia could contribute to the bulk and spatial tissue signals. In bulk caudate putamen, the increase was evident by 12 months, indicating that the tissue-level change is detectable by middle age. Measurements in identified MSNs at intermediate ages are needed to establish its neuronal time course. IRAK-M restrains signaling downstream of Toll-like receptors (TLRs) and the interleukin-1 (IL-1) receptor in myeloid cells (Kobayashi et al., 2002). In the central nervous system, IRAK-M has been described mainly in microglia (Liang et al., 2023). Few studies have investigated the role of IRAK-M in neurons. In human hippocampal tissue, *IRAK3* expression was reported to increase about two-fold with age, but the expressing cell type was not identified (Cribbs et al., 2012). In human brain, microglial transcriptional programs, in particular interferon-γ signaling, were associated with differences between individuals in the pace of neuronal aging (Lim and Vendruscolo, 2026). Together with age-related changes in microglial inflammatory responses (Carr et al., 2025), this raises the possibility that increased *Irak3* expression helps aged MSNs adapt to inflammatory signals. Expression of *Tlr2*, *Tlr4*, *Il1r1*, *Myd88*, and *Irak4* was, however, low, and *Irak3* induction was not accompanied by broad enrichment of NF-κB signaling or coordinated increases in the measured NF-κB target transcripts. Low-abundance transcripts can be missed by single-cell RNA sequencing, and therefore the functional capacity of the upstream pathway remains uncertain. IRAK-M protein measurements and responses to TLR or IL-1 stimulation in identified MSNs would establish whether its increased transcript abundance has the regulatory consequences predicted from immune cells.

Findings from experimental models of Parkinson’s disease and stroke raise the possibility that IRAK-M also limits injury in the brain. IRAK-M deficiency worsened dopaminergic injury in a subacute toxin model of Parkinson’s disease (Deng et al., 2023) and neurovascular injury after experimental stroke (Lyu et al., 2018). In retinal pigment epithelial cells, which are not immune cells, IRAK-M abundance declined with age. Furthermore, IRAK-M deficiency accelerated outer retinal degeneration, and restoring IRAK-M was protective (Liu et al., 2024). TLR4 contributed to neurological and behavioral changes in mouse models of Huntington’s disease (Martínez-Gopar et al., 2023), and TLR-related neuroimmune signaling has been implicated in responses to repeated alcohol exposure (Crews et al., 2017). By selectively manipulating *Irak3* expression in D1 or D2 MSNs, future studies could investigate whether its age-related induction alters how each subtype responds to inflammatory or drug-related challenges. Measuring neuronal activity and behavior in the same animals would shed light on the physiological and behavioral consequences of *Irak3* induction during aging.

### 4.3 Anatomical sampling and spatial variation

Gene expression varied with anatomical position within MSN subtypes, including between the nucleus accumbens and olfactory tubercle and along the medial-to-lateral axis of the striatum. Differences in the regions sampled for dissection could therefore produce apparent age-associated changes within a molecularly defined cell population. Adult and aged animals had similar proportions of MSN supertypes and similar predicted anatomical coverage, and the aging signature persisted within inferred striatal zones. These comparisons argue against regional sampling as the primary explanation for the signature. In the human striatum, age-related transcriptional changes were reported to be greater in dorsal zones, and the molecular distinction between zones weakened with age (Kraft et al., 2026), which further indicates that anatomical position should be considered when age effects are compared. Mapping to the adult reference atlas also predicted a larger *Irak3* increase in the lateral than the medial nucleus accumbens. This gradient was most notable in one MSN supertype and was not confirmed by the available tissue sections. Spatially resolved measurements of *Irak3* in identified MSNs are needed to test the anatomical variation predicted here.

### 4.4 Age-associated expression in *Oprm1*-positive MSNs

Expression of *Oprm1*, which encodes the μ-opioid receptor, is enriched in striosomes (Crittenden and Graybiel, 2011). Average *Oprm1* expression was similar in adult and aged animals. Within aged mice, *Oprm1*-positive MSNs had a mean aging-signature score approximately 9% lower than that of matched *Oprm1*-negative MSNs and expressed less *Irak3*. The lower signature score was observed in each aged mouse. Matching by animal, transcriptomic cluster, and sequencing depth helped limit variation in these factors. A complementary comparison using patch and matrix markers independently of *Oprm1* also showed a smaller signature in patch-like cells. The matched single-nucleus comparisons were directionally consistent but inconclusive, and the patch-like versus matrix-like difference did not replicate in nuclei. These results suggest variation in the aging response associated with *Oprm1* expression. They also raise the question of whether age affects responses to μ-opioid receptor activation differently across striatal neuronal subpopulations.

### 4.5 Limitations

The ventral striatal discovery analysis included five mice per age group, with fewer animals in some other neuronal groups. Differences in animal and cell counts affect statistical power and limit comparisons of aging-signature size across neuronal populations. Adult and aged ventral striatal animals were processed on different days. The signature followed age across alternating dates, agreed across collection methods, and was also present in dorsal striatal samples from other animals, which argues against a simple temporal processing effect. Nevertheless, age and processing day were not fully separable in the ventral striatal data. The independent replication that we conducted across methods reduces concern about a dataset-specific artifact; however, a technical contribution cannot be excluded.

The single-nucleus dataset compared 4- and 90-week-old female mice, with two animals per age and two libraries per animal (Allen et al., 2023). Only two animals per age constitute independent biological replicates, limiting the precision of the replication analyses; library-level p values should therefore be interpreted cautiously, and the youngest group was younger than the adult discovery cohort. The criteria for the low-to-high *Irak3* expression pattern were defined after the initial discovery, and the set of qualifying genes and cell groups depended on the cutoffs. Secondary analyses, including the *Oprm1* comparisons, used unadjusted P values, and their findings warrant additional confirmation.

Finally, the data measure RNA abundance, and *Irak3* is a relatively low-abundance transcript (averaging 8 CPM in aged MSNs) detected in a subset of cells. Direct RNA localization, protein measurements, and cell-specific perturbation are needed to establish its cellular distribution and functional role.

### 4.6 Conclusion

Aging is accompanied by a broad, shared transcriptional response in D1 and D2 striatal MSNs, with a pronounced induction of the innate immune regulator *Irak3*. *Irak3* was the only one of 32,285 genes that met the stringent criteria for low adult and high aged expression in both MSN types, and MSN groups were the only ones of 363 cell groups in which *Irak3* met these criteria. Convergent evidence across datasets identifies this change as a reproducible molecular feature of striatal aging and a specific target for mechanistic investigation. The smaller signature in *Oprm1*-positive MSNs further suggests that striatal neuronal subpopulations differ in their response to age. Establishing the role of IRAK-M in these populations could provide insight into how molecular changes during aging affect striatal function.

## 5 Statements

### Data availability

All data analyzed in this study are public. The aging atlas and the adult spatial atlas are available from the Allen Brain Cell Atlas (datasets Zeng-Aging-Mouse-10Xv3 and MERFISH-C57BL6J-638850). The replication datasets are available from the Gene Expression Omnibus (GSE207848, GSE212336, GSE212903, GSE233983), the CELLxGENE collection of Allen et al. (2023) and Zenodo (record 13883177). The tables behind every figure are provided as supplementary material.

### Code availability

The analysis scripts will be deposited in a public repository on submission.

### Ethics statement

The study used only published, publicly available data. No new animal experiments were performed.

### Author contributions

SG: Formal analysis, Validation, Writing – review & editing. QS: Supervision, Validation, Writing – review & editing. AB: Conceptualization, Formal analysis, Methodology, Visualization, Writing – original draft, Writing – review & editing.

### Generative AI statement

During the preparation of this work, A.B. used Claude (model Claude Fable 5.2; Anthropic) to write the analysis code, prepare figures, edit the manuscript text and figure legends, and check spelling and grammar. Gemini 3.1 Pro (Google), run in Google Colab, was used to write and run the code of the independent re-analysis described in Supplementary Note 1. S.G. and Q.S. used Codex (model GPT-6; OpenAI) to write and run the code of their analyses described in Supplementary Note 1. ChatGPT (OpenAI) was used to draw the schematic illustrations of Figure 1. The statistical tests were carried out with established, published software (see 2.8). After using AI tools, the authors reviewed and edited the content, verified the main results with the analyses described in Supplementary Note 1, and take full responsibility for the content of the publication.

## Acknowledgments.

The analyses were run on the HiPerGator computing cluster of the University of Florida. We thank the laboratories that made their datasets public and Dr. Kelly Jin (Allen Institute) for confirming that the date in the library labels of the atlas marks the day on which each animal was euthanized, the tissue was dissected, and the library was prepared.

## 7 Supplementary material

Supplementary Note 1, Supplementary Tables 1 to 3, and Supplementary Figures 1 to 14 with their legends are provided in the Supplementary Material file.

