## Supplemental tables and figures for "Aging induces expression of the innate immune regulator *Irak3* in striatal D1 and D2 medium spiny neurons of mice: a single-cell transcriptomic analysis"

**Contents**

Supplementary Note 1. Verification of the animal-level analysis and of the bulk-tissue replication

Supplementary Table 1. *Irak3* expression in 17 neuronal groups linked to brain aging

Supplementary Table 2. *Irak3* expression in all 363 cell groups of the discovery dataset

Supplementary Table 3. Verification of the animal-level analysis

Supplementary Figures 1 to 14

Supplementary references

Abbreviations: CPM, counts per million; MERFISH, multiplexed error-robust fluorescence in situ hybridization; MSN, medium spiny neuron. Supplementary Figures 1 to 14 and their legends follow at the end of this file.

**Supplementary Note 1. Verification of the animal-level analysis and of the bulk-tissue replication**

The animal-level analysis of ventral striatal D1 and D2 MSNs was verified in five ways. The results are summarized in Supplementary Table 3.

**Independent re-analysis.** The count table (20 samples, 32,285 genes) was re-analyzed with code written by a second generative AI system (Gemini 3.1 Pro in Google Colab; Google). This system received the count table, the sample sheet, and a written description of the analysis steps. It received neither the code nor the results of the primary analysis, and no gene of interest was named. Coding errors were corrected by the same system after the error messages were returned to it, and the description was clarified on two points (the handling of genes tested in only one cell type and the less stringent criteria). The re-analysis used PyDESeq2 0.6.0 with the same count filter, design, and significance threshold. It identified 1,309 age-associated genes in D1 MSNs and 897 in D2 MSNs (primary analysis: 1,310 and 897). *Irak3* ranked third in D1 MSNs (9.3-fold; adjusted p = 4 x 10^-45), first in D2 MSNs (5.0-fold; adjusted p = 1 x 10^-47), and first when D1 and D2 MSNs were combined. It was the only gene that met the stringent criteria for the low-to-high expression pattern, and 11 genes met the less stringent criteria, as in the primary analysis.

**Aggregation of cells per animal.** The summation of raw counts per region, cell type, and animal was repeated with separately written code that reads the released count matrix directly. All 3,369 samples of the animal-level table (1,144,262 cells) were identical to the original table for every gene (108,768,165 values).

**Exclusion of single animals.** The test was repeated ten times, each time without one of the ten animals. *Irak3* ranked first to third in D1 MSNs (8.2- to 10.7-fold) and first or second in D2 MSNs (4.7- to 5.3-fold), with an adjusted p value of at most 2 x 10^-33 in every run, and it was the only gene that met the stringent criteria in all ten runs. The number of age-associated genes ranged from 796 to 1,375 in D1 MSNs and from 501 to 984 in D2 MSNs. Of the genes identified in the full analysis, 53 to 84% remained significant, and all retained their direction of change.

**Other statistical tools.** The count table was also tested in R 4.4.3 with DESeq2 1.44.0 (Love et al., 2014), edgeR 4.2.2 (quasi-likelihood F test) (Robinson et al., 2010; Chen et al., 2025), and limma 3.60.6 (voom) (Law et al., 2014; Ritchie et al., 2015), with the same count filter, design, and significance threshold. *Irak3* ranked third in D1 MSNs and first in D2 MSNs with every tool. DESeq2 in R gave 1,301 and 890 age-associated genes in D1 and D2 MSNs, edgeR 753 and 508, and limma-voom 765 and 514; 712 and 477 genes were significant with all three tools. Fold changes were highly correlated between tools (Spearman 0.97 to 0.99). The number of age-associated genes therefore depends on the statistical tool and on the animals included, whereas the direction of the changes and the *Irak3* result do not.

**Blinded analysis by two of the authors. The count table**, the sample sheet, and written instructions were sent to S.G. and Q.S., who did not know the results at that time. They received neither the code nor the results of the primary analysis, and no gene of interest was named. The criteria for agreement were fixed before the results were returned. The analysis was performed in R 4.5.1 with DESeq2 1.48.2, and the code was written and run with an AI coding assistant (OpenAI Codex, GPT-6). The same count filter, design, and significance threshold were used. The number of genes that passed the count filter was identical to that of the primary analysis (17,835 in D1 MSNs, 17,146 in D2 MSNs, and 19,216 when D1 and D2 MSNs were combined). The analysis identified 1,302 age-associated genes in D1 MSNs, 899 in D2 MSNs, and 1,390 in the combined analysis (primary analysis: 1,310, 897, and 1,385), and the log2 fold changes of all genes were nearly identical to those of the primary analysis (Pearson correlation above 0.999 in each analysis). *Irak3* ranked third in D1 MSNs (9.3-fold), first in D2 MSNs (5.0-fold), and first in the combined analysis (6.9-fold). Of the 1,500 genes that were significant in D1 or D2 MSNs, 98.7% changed in the same direction in both (Spearman 0.93). *Irak3* was the only gene that met the stringent criteria for the low-to-high expression pattern, and the same 11 genes met the less stringent criteria. S.G. and Q.S. also performed an analysis of their own design, in which the proportion of sorted cells in each sample was added to the model. In this analysis, *Irak3* ranked first in both D1 MSNs (9.4-fold) and D2 MSNs (5.0-fold), and 1,148 of 1,302 and 783 of 899 genes remained significant. They noted that no processing day included animals of both ages, so that age and processing day cannot be separated statistically in the ventral striatal data (see Section 2.7 and the limitations in the Discussion).

**Bulk-tissue replication dataset.** S.G. and Q.S. also repeated the analysis of the bulk-tissue dataset of Hahn et al. (2023). They received the public count table, the sample sheet, the list of striatal aging genes, and written instructions, but not the results of the primary analysis for this dataset, and the criteria for agreement were again fixed in advance. The analysis was performed with the same software and coding assistant as above, and the sample annotation was checked against the records of the Gene Expression Omnibus. For the caudate putamen (58 samples), the results were identical to those of the primary analysis: *Irak3* expression was 2.9, 5.6, 6.9, and 8.2 CPM at 3, 12, 15, and 18 months (1.9-fold at 12 months), the Spearman correlation with age was 0.55, and 82% of 1,020 striatal aging genes changed in the same direction (Spearman 0.59). With exact Mann-Whitney tests, *Irak3* expression was higher than at 3 months at every later age (p = 0.004 at 12 months; 0.006 with the normal approximation used in the primary analysis). In an analysis of their own design, they fitted a DESeq2 model to the raw counts of the caudate putamen with sex and age as a continuous variable. *Irak3* expression increased 1.7-fold per 12 months (adjusted p = 1 x 10^-8; rank 76 of 14,166 genes). The correlation with age was also present when the two oldest age groups, which included only males, were excluded (Spearman 0.62; 0.65 in females and 0.62 in males), and when each mouse was omitted in turn (0.53 to 0.60). They noted that changes in the proportions of cell types can contribute to an age trend in bulk tissue.

These analyses concern the animal-level statistics of the discovery dataset and one of the three replication datasets (bulk tissue). They do not cover the other replication datasets or the spatial and *Oprm1* analyses. The code and the result tables of these analyses will be made available with the scripts.

**Supplementary Table 1**

**Supplementary Table 1. *Irak3* expression in 17 neuronal groups linked to brain aging.** Discovery dataset of Jin et al. (2025) (single-cell RNA sequencing, not spatial). Aged (18 months) versus adult (2 months) mice. Values are counts per million (CPM), pooled over the animals with at least 20 cells of the group. The fold change (aged relative to adult) is given when the adult value is at least 0.3 CPM. p, Mann-Whitney test on the values of the individual animals; it is not given (n/a) when a group has fewer than 3 animals at one age. Shaded rows, D1 and D2 MSNs.

| **Neuronal group** | **Region** | **Animals (adult / aged)** | **Cells** | ***Irak3* adult (CPM)** | ***Irak3* aged (CPM)** | **Fold change** | **p** |
| --- | --- | --- | --- | --- | --- | --- | --- |
| D1 MSNs | Ventral striatum | 5 / 5 | 16,563 | 1.0 | 8.8 | 8.7 | 0.008 |
| D2 MSNs | Ventral striatum | 5 / 5 | 13,765 | 1.4 | 7.1 | 5.3 | 0.008 |
| D1 MSNs | Dorsal striatum | 3 / 3 | 355 | 1.4 | 13.8 | 9.8 | 0.100 |
| D2 MSNs | Dorsal striatum | 4 / 3 | 395 | 1.4 | 7.2 | 5.1 | 0.050 |
| Cholinergic interneurons | Striatum (pooled across animals) | 15 / 9 | 136 | 0.0 | 0.3 | – | n/a |
| Dopaminergic neurons | Ventral tegmental area and substantia nigra | 8 / 6 | 3,251 | 0.1 | 0.1 | – | 0.843 |
| Serotonergic neurons | Midbrain and pons raphe | 14 / 11 | 2,848 | 0.9 | 0.2 | 0.2 | 0.206 |
| CA1 pyramidal neurons | Hippocampus | 4 / 7 | 22,044 | 0.1 | 0.1 | – | 0.315 |
| CA3 pyramidal neurons | Hippocampus | 4 / 7 | 2,767 | 0.1 | 0.1 | – | 1.000 |
| Dentate gyrus granule cells | Hippocampus | 4 / 7 | 10,609 | 0.0 | 0.1 | – | 0.766 |
| Entorhinal excitatory neurons | Entorhinal cortex | 2 / 7 | 24,174 | 0.2 | 0.5 | – | n/a |
| Layer 2/3 excitatory neurons | Prefrontal cortex | 2 / 4 | 4,691 | 0.3 | 0.8 | – | n/a |
| Layer 5 excitatory neurons | Prefrontal cortex | 2 / 4 | 5,385 | 0.4 | 0.7 | 1.8 | n/a |
| *Pvalb* interneurons | Prefrontal cortex | 2 / 4 | 1,628 | 0.1 | 0.0 | – | n/a |
| *Sst* interneurons | Prefrontal cortex | 2 / 4 | 2,014 | 0.0 | 0.1 | – | n/a |
| Arcuate nucleus neurons | Hypothalamus | 4 / 5 | 2,166 | 0.0 | 0.0 | – | 0.502 |
| Paraventricular and supraoptic neurons | Hypothalamus | 3 / 5 | 1,241 | 1.2 | 1.0 | 0.8 | 1.000 |

*Irak3* expression increased with age only in D1 and D2 MSNs. In dopaminergic neurons it was 0.1 CPM at both ages, and in hippocampal, entorhinal, prefrontal, serotonergic, and hypothalamic neurons it remained at or below approximately 1 CPM at both ages. Striatal cholinergic interneurons were too rare to be analyzed per animal and were pooled across animals (57 adult and 79 aged cells; 0 and 2 *Irak3* reads). Basal forebrain cholinergic neurons, noradrenergic neurons of the locus coeruleus, and orexin neurons are not among the labeled cell types of this dataset.

**Supplementary Table 2**

**Supplementary Table 2. *Irak3* expression in all 363 cell groups of the discovery dataset.** Discovery dataset of Jin et al. (2025) (single-cell RNA sequencing, not spatial). Every combination of dissected region and cell type with at least 2 animals per age (222 neuronal groups and 141 groups of glial, vascular, and other non-neuronal cells). Region and cell type are given with the labels of the dataset. *Irak3* expression is the mean of the adult animals and the mean of the aged animals (CPM). No overlap, the values of adult and aged animals do not overlap. Stringent criteria for the low-to-high expression pattern: adult mean at most 1.5 CPM, aged mean at least 4 CPM, aged mean at least 3 times the adult mean after 0.5 CPM had been added to both, and no overlap. Less stringent criteria: adult mean at most 2 CPM, aged mean at least 3 CPM, and no overlap. Shaded rows, the six groups that met the stringent criteria; all six are striatal MSN groups. These groups are listed first, followed by the five groups that met only the less stringent criteria and by all other groups; within each part, groups are ordered by the difference between the aged and the adult mean.

| **Region** | **Cell type** | **Neuronal** | **Animals (adult / aged)** | **Cells** | ***Irak3* adult (CPM)** | ***Irak3* aged (CPM)** | **No overlap** | **Criteria met** |
| --- | --- | --- | --- | --- | --- | --- | --- | --- |
| STR - STRd | STR D1 Gaba | yes | 3 / 3 | 355 | 1.36 | 13.77 | yes | stringent |
| STR - STRv | STR D1 Gaba | yes | 5 / 5 | 16,563 | 0.87 | 8.93 | yes | stringent |
| STR - STRd | STR D2 Gaba | yes | 4 / 3 | 395 | 1.30 | 7.93 | yes | stringent |
| PAL - PAL | STR D1 Gaba | yes | 8 / 3 | 4,859 | 0.68 | 6.81 | yes | stringent |
| STR - STRv | STR D2 Gaba | yes | 5 / 5 | 13,765 | 1.35 | 6.93 | yes | stringent |
| STR - STRv | STR D1 Sema5a Gaba | yes | 5 / 5 | 2,557 | 1.04 | 5.17 | yes | stringent |
| PAL - PAL | VLMC NN | no | 2 / 3 | 187 | 1.62 | 28.11 | yes | less stringent |
| STR - STRv | Microglia NN | no | 4 / 4 | 2,800 | 1.95 | 10.67 | yes | less stringent |
| PAL - PAL | STR D1 Sema5a Gaba | yes | 4 / 3 | 293 | 1.91 | 6.31 | yes | less stringent |
| HPF - ENT | L2/3 IT PPP Glut | yes | 2 / 6 | 1,759 | 1.02 | 3.13 | yes | less stringent |
| HPF - PAR-POST-PRE-SUB-ProS | L2/3 IT PPP Glut | yes | 2 / 5 | 14,213 | 1.44 | 3.47 | yes | less stringent |
| MB - VTA-SN | BAM NN | no | 2 / 2 | 126 | 16.41 | 35.44 | yes | – |
| HPF - ENT | ABC NN | no | 2 / 3 | 298 | 25.16 | 39.20 | yes | – |
| Isocortex - RSP | Endo NN | no | 2 / 5 | 2,555 | 16.80 | 30.21 | no | – |
| P - Pmot/sat-ant | Microglia NN | no | 2 / 4 | 4,216 | 3.47 | 16.50 | yes | – |
| P - Pmot/sat-ant | VLMC NN | no | 2 / 4 | 386 | 8.28 | 21.02 | yes | – |
| P - Pmot/sat-post | VLMC NN | no | 2 / 4 | 300 | 13.90 | 26.01 | yes | – |
| HY - HY | VLMC NN | no | 2 / 4 | 255 | 11.11 | 22.47 | no | – |
| PAL - PAL | Peri NN | no | 4 / 3 | 737 | 5.99 | 16.81 | yes | – |
| MB - PAG-RAmb | SMC NN | no | 2 / 3 | 808 | 6.83 | 17.04 | yes | – |
| Isocortex - ACA | Endo NN | no | 3 / 4 | 2,829 | 14.46 | 24.33 | no | – |
| HY - HY | SMC NN | no | 2 / 4 | 711 | 6.59 | 16.26 | no | – |
| MB - VTA-SN | Endo NN | no | 2 / 4 | 3,717 | 17.66 | 27.19 | yes | – |
| HPF - HIP | VLMC NN | no | 4 / 4 | 301 | 12.70 | 21.84 | no | – |
| HPF - ENT | Peri NN | no | 2 / 6 | 1,651 | 9.85 | 18.79 | no | – |
| STR - sAMY | VLMC NN | no | 2 / 4 | 306 | 7.70 | 16.61 | yes | – |
| P - Pmot/sat-ant | Peri NN | no | 2 / 5 | 1,566 | 9.47 | 18.11 | no | – |
| STR - sAMY | Endo NN | no | 4 / 4 | 3,111 | 13.33 | 21.03 | no | – |
| Isocortex - RSP | VLMC NN | no | 2 / 2 | 250 | 10.64 | 17.91 | no | – |
| P - Pmot/sat-post | Microglia NN | no | 2 / 3 | 2,035 | 7.04 | 13.95 | yes | – |
| STR - STRd | Microglia NN | no | 4 / 4 | 3,563 | 2.78 | 9.58 | yes | – |
| STR - STRv | Endo NN | no | 5 / 4 | 1,593 | 16.05 | 22.74 | no | – |
| HPF - HIP | Peri NN | no | 4 / 7 | 1,046 | 13.73 | 20.38 | no | – |
| Isocortex - ACA | Microglia NN | no | 3 / 4 | 3,792 | 3.88 | 10.48 | yes | – |
| Isocortex - AI | BAM NN | no | 2 / 3 | 376 | 11.23 | 17.81 | no | – |
| STR - sAMY | Peri NN | no | 2 / 4 | 969 | 14.59 | 20.41 | no | – |
| MB - VTA-SN | Peri NN | no | 2 / 7 | 1,209 | 15.89 | 21.61 | no | – |
| HPF - ENT | BAM NN | no | 2 / 5 | 623 | 13.71 | 19.41 | no | – |
| Isocortex - ACA | Peri NN | no | 3 / 3 | 748 | 9.96 | 15.64 | no | – |
| MB - VTA-SN | Microglia NN | no | 3 / 3 | 6,538 | 5.08 | 10.53 | yes | – |
| HPF - PAR-POST-PRE-SUB-ProS | MOL NN | no | 2 / 5 | 3,687 | 7.48 | 12.42 | yes | – |
| Isocortex - RSP | Microglia NN | no | 2 / 4 | 2,956 | 3.73 | 8.64 | yes | – |
| HPF - ENT | Endo NN | no | 2 / 7 | 5,333 | 13.38 | 18.25 | no | – |
| HPF - HIP | Endo NN | no | 4 / 7 | 3,359 | 14.64 | 19.23 | no | – |
| HPF - PAR-POST-PRE-SUB-ProS | Microglia NN | no | 2 / 4 | 3,252 | 3.70 | 8.05 | yes | – |
| STR - STRv | Peri NN | no | 3 / 3 | 460 | 9.28 | 13.63 | no | – |
| STR - STRd | MOL NN | no | 4 / 4 | 5,014 | 6.15 | 10.48 | yes | – |
| STR - sAMY | Microglia NN | no | 2 / 4 | 6,114 | 3.71 | 7.88 | yes | – |
| MB - PAG-RAmb | MOL NN | no | 8 / 5 | 14,707 | 8.40 | 12.55 | no | – |
| PAL - PAL | STR D2 Gaba | yes | 8 / 3 | 3,491 | 1.00 | 5.09 | no | – |
| HPF - HIP | SMC NN | no | 4 / 5 | 573 | 3.82 | 7.67 | no | – |
| Isocortex - AI | Microglia NN | no | 2 / 3 | 6,656 | 2.27 | 6.11 | yes | – |
| MB - PAG-RAmb | Microglia NN | no | 3 / 4 | 2,453 | 6.49 | 10.33 | no | – |
| PAL - PAL | Microglia NN | no | 7 / 3 | 4,933 | 5.27 | 9.11 | no | – |
| HPF - PAR-POST-PRE-SUB-ProS | Peri NN | no | 2 / 4 | 667 | 10.42 | 14.23 | no | – |
| PAL - PAL | MOL NN | no | 8 / 3 | 20,009 | 6.41 | 10.22 | yes | – |
| Isocortex - RSP | MOL NN | no | 2 / 5 | 6,517 | 8.23 | 12.02 | no | – |
| P - Pmot/sat-post | SMC NN | no | 2 / 3 | 669 | 4.68 | 8.47 | no | – |
| HY - HY | MOL NN | no | 4 / 5 | 6,598 | 7.21 | 10.89 | no | – |
| P - Pmot/sat-ant | Endo NN | no | 2 / 5 | 4,717 | 17.73 | 21.28 | no | – |
| P - Pmot/sat-ant | MOL NN | no | 5 / 5 | 22,898 | 8.45 | 12.00 | no | – |
| HPF - HIP | MOL NN | no | 4 / 7 | 6,013 | 7.55 | 11.06 | yes | – |
| HPF - ENT | SMC NN | no | 2 / 5 | 758 | 7.96 | 11.38 | no | – |
| HPF - PAR-POST-PRE-SUB-ProS | HPF CR Glut | yes | 2 / 4 | 297 | 1.67 | 5.06 | no | – |
| PAL - PAL | Endo NN | no | 7 / 3 | 2,199 | 16.44 | 19.82 | no | – |
| MB - VTA-SN | MOL NN | no | 8 / 7 | 19,816 | 7.68 | 11.01 | no | – |
| STR - sAMY | SMC NN | no | 2 / 4 | 1,001 | 9.04 | 12.26 | no | – |
| P - Pmot/sat-post | MOL NN | no | 5 / 5 | 16,036 | 8.22 | 11.36 | no | – |
| Isocortex - AI | Endo NN | no | 2 / 4 | 3,286 | 15.80 | 18.94 | no | – |
| STR - STRd | Endo NN | no | 4 / 4 | 3,031 | 18.34 | 21.41 | no | – |
| HPF - ENT | HPF CR Glut | yes | 2 / 5 | 326 | 0.00 | 2.98 | no | – |
| STR - STRv | MOL NN | no | 5 / 4 | 4,417 | 8.01 | 10.93 | yes | – |
| MB - PAG-RAmb | Endo NN | no | 5 / 4 | 4,470 | 16.77 | 19.62 | no | – |
| Isocortex - AI | MOL NN | no | 3 / 4 | 4,495 | 8.44 | 11.22 | no | – |
| HPF - ENT | ENTmv-PA-COAp Glut | yes | 2 / 3 | 654 | 0.00 | 2.62 | yes | – |
| HPF - PAR-POST-PRE-SUB-ProS | SMC NN | no | 2 / 4 | 549 | 8.62 | 11.18 | no | – |
| HPF - HIP | Microglia NN | no | 4 / 7 | 6,073 | 4.25 | 6.79 | no | – |
| STR - sAMY | MOL NN | no | 6 / 5 | 9,208 | 6.98 | 9.43 | no | – |
| HPF - PAR-POST-PRE-SUB-ProS | VLMC NN | no | 2 / 2 | 222 | 8.17 | 10.53 | no | – |
| HY - HY | Microglia NN | no | 2 / 5 | 3,045 | 7.83 | 10.10 | no | – |
| HPF - HIP | HPF CR Glut | yes | 4 / 4 | 467 | 2.18 | 4.29 | no | – |
| Isocortex - ACA | MOL NN | no | 3 / 5 | 4,985 | 7.69 | 9.70 | no | – |
| P - Pmot/sat-ant | OPC NN | no | 5 / 5 | 6,680 | 0.30 | 2.31 | yes | – |
| HPF - PAR-POST-PRE-SUB-ProS | L2 IT PPP-APr Glut | yes | 2 / 5 | 3,413 | 1.08 | 2.74 | yes | – |
| P - Pmot/sat-ant | SMC NN | no | 2 / 4 | 1,138 | 9.39 | 11.03 | no | – |
| Isocortex - AI | COP NN | no | 3 / 3 | 317 | 0.18 | 1.73 | no | – |
| HY - HY | Peri NN | no | 2 / 5 | 1,132 | 17.75 | 19.28 | no | – |
| HPF - ENT | Microglia NN | no | 2 / 6 | 6,423 | 3.99 | 5.46 | no | – |
| HPF - PAR-POST-PRE-SUB-ProS | Endo NN | no | 2 / 4 | 2,065 | 15.42 | 16.82 | no | – |
| MB - PAG-RAmb | PDTg-PCG Pax6 Gaba | yes | 5 / 4 | 426 | 0.59 | 1.94 | no | – |
| MB - PAG-RAmb | OPC NN | no | 8 / 5 | 7,718 | 0.16 | 1.49 | yes | – |
| STR - sAMY | HPF CR Glut | yes | 6 / 2 | 408 | 0.26 | 1.59 | no | – |
| P - Pmot/sat-post | OPC NN | no | 5 / 5 | 5,872 | 0.59 | 1.79 | no | – |
| PAL - PAL | SMC NN | no | 2 / 3 | 586 | 7.50 | 8.61 | no | – |
| HPF - ENT | IT EP-CLA Glut | yes | 2 / 5 | 429 | 0.32 | 1.42 | no | – |
| HY - HY | Endo NN | no | 2 / 5 | 2,838 | 17.19 | 18.28 | no | – |
| Isocortex - AI | L5/6 IT TPE-ENT Glut | yes | 3 / 4 | 383 | 0.63 | 1.69 | no | – |
| P - Pmot/sat-ant | COP NN | no | 5 / 3 | 330 | 0.00 | 0.89 | no | – |
| HPF - ENT | MOL NN | no | 2 / 7 | 3,885 | 9.53 | 10.42 | no | – |
| HPF - ENT | L5/6 IT TPE-ENT Glut | yes | 2 / 7 | 1,716 | 0.75 | 1.61 | no | – |
| HY - HY | OPC NN | no | 4 / 5 | 5,436 | 0.35 | 1.14 | no | – |
| Isocortex - AI | VLMC NN | no | 2 / 3 | 343 | 10.96 | 11.74 | no | – |
| Isocortex - RSP | L2/3 IT RSP Glut | yes | 2 / 5 | 13,027 | 0.81 | 1.57 | yes | – |
| MB - VTA-SN | OPC NN | no | 8 / 7 | 7,076 | 0.50 | 1.25 | no | – |
| HPF - PAR-POST-PRE-SUB-ProS | L2/3 IT RSP Glut | yes | 2 / 2 | 227 | 5.49 | 6.23 | no | – |
| MB - PAG-RAmb | Astroependymal NN | no | 2 / 3 | 493 | 0.00 | 0.74 | no | – |
| Isocortex - PL-ILA-ORB | OPC NN | no | 2 / 4 | 3,196 | 0.21 | 0.85 | no | – |
| HPF - PAR-POST-PRE-SUB-ProS | L6b/CT ENT Glut | yes | 2 / 5 | 1,819 | 0.19 | 0.78 | yes | – |
| STR - sAMY | OPC NN | no | 6 / 5 | 9,171 | 0.16 | 0.75 | yes | – |
| Isocortex - ACA | OPC NN | no | 3 / 4 | 3,398 | 0.00 | 0.58 | yes | – |
| MB - PAG-RAmb | SCig Foxb1 Glut | yes | 7 / 2 | 402 | 0.00 | 0.58 | no | – |
| Isocortex - ACA | Astro-TE NN | no | 3 / 4 | 12,301 | 0.16 | 0.73 | no | – |
| HY - HY | TU-ARH Otp Six6 Gaba | yes | 4 / 5 | 1,187 | 0.34 | 0.83 | no | – |
| HY - HY | DMH Nkx2-4 Glut | yes | 4 / 5 | 1,304 | 0.09 | 0.57 | no | – |
| STR - STRd | L6 CT CTX Glut | yes | 4 / 2 | 350 | 0.74 | 1.22 | no | – |
| HPF - PAR-POST-PRE-SUB-ProS | NP PPP Glut | yes | 2 / 5 | 1,127 | 0.00 | 0.45 | no | – |
| HY - HY | DMH-LHA Gsx1 Gaba | yes | 4 / 5 | 874 | 0.54 | 0.98 | no | – |
| Isocortex - RSP | L2/3 IT CTX Glut | yes | 2 / 5 | 4,142 | 0.18 | 0.62 | yes | – |
| P - Pmot/sat-post | PRNc Otp Gly-Gaba | yes | 4 / 5 | 916 | 0.37 | 0.81 | no | – |
| Isocortex - AI | L2/3 IT CTX Glut | yes | 3 / 4 | 4,798 | 0.23 | 0.65 | no | – |
| Isocortex - PL-ILA-ORB | L5 IT CTX Glut | yes | 2 / 4 | 3,826 | 0.54 | 0.96 | yes | – |
| P - Pmot/sat-ant | PRNc-NI-SG-RPO Vsx2 Nr4a2 Glut | yes | 3 / 2 | 235 | 0.00 | 0.40 | no | – |
| Isocortex - ACA | L2/3 IT CTX Glut | yes | 3 / 5 | 6,331 | 0.17 | 0.55 | yes | – |
| STR - STRd | OPC NN | no | 3 / 4 | 2,499 | 0.09 | 0.47 | yes | – |
| HPF - HIP | OPC NN | no | 4 / 7 | 5,957 | 0.14 | 0.51 | no | – |
| Isocortex - PL-ILA-ORB | L2/3 IT CTX Glut | yes | 2 / 4 | 4,691 | 0.42 | 0.79 | yes | – |
| HPF - ENT | L2/3 IT ENT Glut | yes | 2 / 7 | 5,095 | 0.18 | 0.55 | yes | – |
| HPF - PAR-POST-PRE-SUB-ProS | OPC NN | no | 2 / 5 | 4,135 | 0.18 | 0.54 | no | – |
| PAL - PAL | OPC NN | no | 8 / 3 | 8,172 | 0.45 | 0.80 | no | – |
| HPF - PAR-POST-PRE-SUB-ProS | Lamp5 Gaba | yes | 2 / 5 | 501 | 0.00 | 0.35 | no | – |
| HY - HY | PRC-PAG Pax6 Glut | yes | 2 / 5 | 330 | 0.00 | 0.35 | no | – |
| P - Pmot/sat-post | Astro-NT NN | no | 5 / 5 | 12,846 | 0.11 | 0.46 | no | – |
| MB - PAG-RAmb | Astro-NT NN | no | 8 / 4 | 28,950 | 0.11 | 0.45 | no | – |
| Isocortex - RSP | Vip Gaba | yes | 2 / 4 | 763 | 0.00 | 0.33 | no | – |
| HY - HY | TMd-DMH Foxd2 Gaba | yes | 4 / 5 | 706 | 0.00 | 0.29 | no | – |
| STR - STRd | Astro-TE NN | no | 4 / 4 | 10,215 | 0.00 | 0.29 | yes | – |
| HY - HY | PVR Six3 Sox3 Gaba | yes | 4 / 5 | 613 | 0.00 | 0.28 | no | – |
| STR - STRv | Astro-TE NN | no | 5 / 4 | 10,069 | 0.04 | 0.31 | no | – |
| HPF - ENT | Lamp5 Gaba | yes | 2 / 6 | 1,049 | 0.00 | 0.26 | no | – |
| Isocortex - AI | L5 IT CTX Glut | yes | 3 / 4 | 1,604 | 0.55 | 0.81 | no | – |
| Isocortex - AI | OPC NN | no | 3 / 4 | 5,610 | 0.15 | 0.41 | no | – |
| Isocortex - RSP | L5 ET CTX Glut | yes | 2 / 4 | 1,202 | 0.08 | 0.34 | no | – |
| MB - PAG-RAmb | SNc-VTA-RAmb Foxa1 Dopa | yes | 8 / 5 | 2,242 | 0.13 | 0.38 | no | – |
| MB - PAG-RAmb | PAG-PPN Pax5 Sox21 Gaba | yes | 8 / 5 | 2,089 | 0.23 | 0.46 | no | – |
| MB - PAG-RAmb | COP NN | no | 6 / 3 | 388 | 0.63 | 0.86 | no | – |
| MB - PAG-RAmb | PRT Tcf7l2 Gaba | yes | 7 / 5 | 1,236 | 0.03 | 0.26 | no | – |
| STR - STRv | OPC NN | no | 5 / 4 | 2,866 | 0.09 | 0.32 | no | – |
| PAL - PAL | NDB-SI-ant Prdm12 Gaba | yes | 3 / 3 | 369 | 0.06 | 0.27 | no | – |
| Isocortex - ACA | L5 NP CTX Glut | yes | 3 / 5 | 2,683 | 2.09 | 2.28 | no | – |
| Isocortex - PL-ILA-ORB | L4/5 IT CTX Glut | yes | 2 / 4 | 8,045 | 0.41 | 0.60 | yes | – |
| HPF - ENT | Pvalb chandelier Gaba | yes | 2 / 5 | 303 | 0.00 | 0.17 | no | – |
| HY - HY | DMH Hmx2 Gaba | yes | 4 / 5 | 1,481 | 0.00 | 0.17 | no | – |
| HY - HY | Tanycyte NN | no | 9 / 5 | 1,936 | 0.38 | 0.56 | no | – |
| MB - PAG-RAmb | IF-RL-CLI-PAG Foxa1 Glut | yes | 8 / 5 | 1,810 | 0.00 | 0.17 | no | – |
| HPF - ENT | L2/3 IT PIR-ENTl Glut | yes | 2 / 7 | 3,933 | 0.14 | 0.30 | yes | – |
| Isocortex - RSP | OPC NN | no | 2 / 5 | 2,743 | 0.19 | 0.35 | no | – |
| HPF - HIP | Lamp5 Lhx6 Gaba | yes | 3 / 7 | 533 | 0.00 | 0.15 | no | – |
| MB - PAG-RAmb | DTN-LDT-IPN Otp Pax3 Gaba | yes | 8 / 5 | 1,670 | 0.03 | 0.17 | no | – |
| MB - PAG-RAmb | PAG Pou4f3 Glut | yes | 8 / 5 | 3,284 | 0.07 | 0.22 | no | – |
| STR - sAMY | COP NN | no | 5 / 3 | 563 | 0.30 | 0.45 | no | – |
| HY - HY | ARH-PVp Tbx3 Gaba | yes | 4 / 5 | 1,023 | 0.00 | 0.14 | no | – |
| Isocortex - ACA | Lamp5 Gaba | yes | 3 / 5 | 916 | 0.15 | 0.29 | no | – |
| Isocortex - RSP | Astro-TE NN | no | 2 / 5 | 13,796 | 0.11 | 0.25 | no | – |
| STR - STRv | Sst Chodl Gaba | yes | 2 / 4 | 259 | 0.00 | 0.14 | no | – |
| HPF - ENT | Astro-TE NN | no | 2 / 7 | 25,959 | 0.09 | 0.23 | no | – |
| HPF - HIP | DG Glut | yes | 4 / 7 | 10,609 | 0.05 | 0.18 | no | – |
| Isocortex - RSP | Peri NN | no | 2 / 5 | 864 | 9.88 | 10.01 | no | – |
| Isocortex - ACA | Pvalb Gaba | yes | 3 / 5 | 978 | 0.05 | 0.18 | no | – |
| Isocortex - PL-ILA-ORB | L5 ET CTX Glut | yes | 2 / 4 | 1,559 | 0.00 | 0.12 | no | – |
| PAL - PAL | Astro-TE NN | no | 7 / 3 | 5,150 | 0.03 | 0.16 | no | – |
| Isocortex - RSP | L5 IT CTX Glut | yes | 2 / 5 | 4,302 | 0.20 | 0.31 | no | – |
| MB - PAG-RAmb | MRN-VTN-PPN Pax5 Cdh23 Gaba | yes | 7 / 3 | 589 | 0.11 | 0.22 | no | – |
| P - Pmot/sat-post | MB-MY Tph2 Glut-Sero | yes | 3 / 5 | 506 | 0.00 | 0.11 | no | – |
| P - Pmot/sat-post | PDTg Otp Shroom3 Gaba | yes | 4 / 5 | 508 | 0.00 | 0.11 | no | – |
| HPF - ENT | OPC NN | no | 2 / 7 | 7,588 | 0.31 | 0.41 | no | – |
| Isocortex - AI | L4/5 IT CTX Glut | yes | 3 / 4 | 6,098 | 0.32 | 0.42 | no | – |
| MB - PAG-RAmb | Ependymal NN | no | 2 / 4 | 1,327 | 0.12 | 0.22 | no | – |
| HPF - PAR-POST-PRE-SUB-ProS | CA1-ProS Glut | yes | 2 / 5 | 3,131 | 0.17 | 0.26 | no | – |
| MB - PAG-RAmb | PAG-ND-PCG Onecut1 Gaba | yes | 7 / 4 | 743 | 0.09 | 0.17 | no | – |
| STR - STRv | STR Prox1 Lhx6 Gaba | yes | 3 / 2 | 321 | 0.11 | 0.21 | no | – |
| HY - HY | BST-MPN Six3 Nrgn Gaba | yes | 4 / 5 | 1,384 | 0.00 | 0.08 | no | – |
| P - Pmot/sat-ant | PG-TRN-LRN Fat2 Glut | yes | 5 / 5 | 3,931 | 0.05 | 0.13 | no | – |
| HPF - ENT | Sst Gaba | yes | 2 / 6 | 1,961 | 0.00 | 0.07 | no | – |
| MB - PAG-RAmb | LDT-PCG Vsx2 Lhx4 Glut | yes | 8 / 5 | 2,412 | 0.03 | 0.09 | no | – |
| MB - PAG-RAmb | PAG-MRN Tfap2b Glut | yes | 8 / 5 | 3,371 | 0.03 | 0.10 | no | – |
| HY - HY | PVHd-SBPV Six3 Prox1 Gaba | yes | 4 / 5 | 2,403 | 0.00 | 0.06 | no | – |
| Isocortex - AI | IT EP-CLA Glut | yes | 3 / 4 | 3,196 | 0.13 | 0.19 | no | – |
| Isocortex - AI | Vip Gaba | yes | 3 / 4 | 1,623 | 0.04 | 0.10 | no | – |
| MB - PAG-RAmb | IPN-LDT Vsx2 Nkx6-1 Glut | yes | 7 / 3 | 967 | 0.09 | 0.14 | no | – |
| MB - PAG-RAmb | PAG-MRN-RN Foxa2 Gaba | yes | 8 / 5 | 1,123 | 0.12 | 0.18 | no | – |
| P - Pmot/sat-post | Endo NN | no | 2 / 5 | 3,844 | 15.26 | 15.32 | no | – |
| P - Pmot/sat-post | LDT-PCG Vsx2 Lhx4 Glut | yes | 5 / 5 | 3,848 | 0.03 | 0.09 | no | – |
| HY - HY | DMH Hmx2 Glut | yes | 4 / 5 | 759 | 0.00 | 0.05 | no | – |
| HY - HY | MPN-MPO-PVpo Hmx2 Glut | yes | 4 / 5 | 2,032 | 0.00 | 0.05 | no | – |
| Isocortex - ACA | Sst Gaba | yes | 3 / 5 | 1,564 | 0.00 | 0.05 | no | – |
| Isocortex - AI | Pvalb Gaba | yes | 3 / 4 | 1,457 | 0.00 | 0.05 | no | – |
| MB - PAG-RAmb | SC-PAG Lef1 Emx2 Gaba | yes | 8 / 5 | 1,702 | 0.16 | 0.21 | no | – |
| STR - sAMY | Astro-TE NN | no | 5 / 5 | 15,200 | 0.10 | 0.15 | no | – |
| HPF - ENT | L6b/CT ENT Glut | yes | 2 / 7 | 11,346 | 0.11 | 0.15 | no | – |
| HPF - PAR-POST-PRE-SUB-ProS | Pvalb Gaba | yes | 2 / 5 | 424 | 0.14 | 0.18 | no | – |
| HY - HY | PVpo-VMPO-MPN Hmx2 Gaba | yes | 4 / 5 | 2,664 | 0.00 | 0.04 | no | – |
| Isocortex - ACA | L6 CT CTX Glut | yes | 3 / 5 | 11,311 | 0.12 | 0.15 | no | – |
| Isocortex - ACA | L6 IT CTX Glut | yes | 3 / 5 | 5,791 | 0.15 | 0.19 | no | – |
| Isocortex - PL-ILA-ORB | L6 IT CTX Glut | yes | 2 / 4 | 3,815 | 0.40 | 0.44 | no | – |
| Isocortex - PL-ILA-ORB | L6b CTX Glut | yes | 2 / 3 | 254 | 0.65 | 0.69 | no | – |
| P - Pmot/sat-post | PRP-NI-PRNc-GRN Otp Glut | yes | 4 / 5 | 636 | 0.35 | 0.39 | no | – |
| HPF - HIP | SUB-ProS Glut | yes | 2 / 6 | 590 | 0.00 | 0.03 | no | – |
| HPF - PAR-POST-PRE-SUB-ProS | SUB-ProS Glut | yes | 2 / 5 | 3,412 | 0.09 | 0.12 | no | – |
| HY - HY | PMv-TMv Pitx2 Glut | yes | 4 / 3 | 543 | 0.22 | 0.26 | no | – |
| Isocortex - ACA | L4/5 IT CTX Glut | yes | 3 / 5 | 6,178 | 0.24 | 0.27 | no | – |
| Isocortex - AI | Astro-TE NN | no | 3 / 4 | 13,050 | 0.08 | 0.12 | no | – |
| Isocortex - PL-ILA-ORB | Sst Gaba | yes | 2 / 4 | 2,014 | 0.04 | 0.07 | no | – |
| Isocortex - RSP | L4 RSP-ACA Glut | yes | 2 / 4 | 1,643 | 0.01 | 0.05 | no | – |
| MB - PAG-RAmb | IC Six3 En2 Gaba | yes | 8 / 5 | 1,192 | 0.04 | 0.07 | no | – |
| MB - PAG-RAmb | IPN Otp Crisp1 Gaba | yes | 8 / 5 | 3,079 | 0.01 | 0.04 | no | – |
| MB - PAG-RAmb | PAG Pou4f2 Mesi2 Glut | yes | 8 / 5 | 6,196 | 0.04 | 0.07 | no | – |
| MB - VTA-SN | SNc-VTA-RAmb Foxa1 Dopa | yes | 8 / 6 | 3,251 | 0.09 | 0.11 | no | – |
| HPF - HIP | CA3 Glut | yes | 4 / 7 | 2,767 | 0.12 | 0.13 | no | – |
| HY - HY | PVH-SO-PVa Otp Glut | yes | 3 / 5 | 1,241 | 1.00 | 1.01 | no | – |
| MB - PAG-RAmb | LDT Vsx2 Nkx6-1 Nfib Glut | yes | 8 / 5 | 1,641 | 0.03 | 0.05 | no | – |
| MB - VTA-SN | SNr-VTA Pax5 Npas1 Gaba | yes | 8 / 6 | 839 | 0.17 | 0.18 | no | – |
| P - Pmot/sat-post | DTN-LDT-IPN Otp Pax3 Gaba | yes | 5 / 5 | 3,080 | 0.02 | 0.02 | no | – |
| HPF - ENT | L2 IT ENT-po Glut | yes | 2 / 5 | 1,430 | 0.11 | 0.11 | no | – |
| HPF - ENT | Lamp5 Lhx6 Gaba | yes | 2 / 3 | 214 | 0.00 | 0.00 | no | – |
| HPF - ENT | Vip Gaba | yes | 2 / 6 | 1,135 | 0.00 | 0.00 | no | – |
| HPF - HIP | Astro-TE NN | no | 4 / 7 | 13,750 | 0.17 | 0.17 | no | – |
| HPF - HIP | CA1-ProS Glut | yes | 4 / 7 | 22,044 | 0.11 | 0.10 | no | – |
| HPF - HIP | COP NN | no | 4 / 2 | 289 | 0.00 | 0.00 | no | – |
| HPF - HIP | Lamp5 Gaba | yes | 2 / 3 | 182 | 0.00 | 0.00 | no | – |
| HPF - HIP | Sncg Gaba | yes | 2 / 4 | 273 | 0.00 | 0.00 | no | – |
| HPF - HIP | Sst Gaba | yes | 3 / 4 | 316 | 0.00 | 0.00 | no | – |
| HPF - PAR-POST-PRE-SUB-ProS | L5 PPP Glut | yes | 2 / 5 | 403 | 0.00 | 0.00 | no | – |
| HPF - PAR-POST-PRE-SUB-ProS | Vip Gaba | yes | 2 / 5 | 1,046 | 0.00 | 0.00 | no | – |
| HY - HY | ARH-PVp Tbx3 Glut | yes | 4 / 5 | 994 | 0.00 | 0.00 | no | – |
| HY - HY | AVPV-MEPO-SFO Tbr1 Glut | yes | 4 / 5 | 574 | 0.00 | 0.00 | no | – |
| HY - HY | DMH Prdm13 Gaba | yes | 4 / 5 | 824 | 0.00 | 0.00 | no | – |
| HY - HY | MEA-BST Lhx6 Nfib Gaba | yes | 3 / 4 | 303 | 0.00 | 0.00 | no | – |
| HY - HY | MM-ant Foxb1 Glut | yes | 4 / 5 | 1,536 | 0.00 | 0.00 | no | – |
| HY - HY | PH-an Pitx2 Glut | yes | 3 / 5 | 349 | 0.00 | 0.00 | no | – |
| HY - HY | PMd-LHA Foxb1 Glut | yes | 4 / 5 | 560 | 0.00 | 0.00 | no | – |
| HY - HY | SI-MPO-LPO Lhx8 Gaba | yes | 2 / 5 | 329 | 0.00 | 0.00 | no | – |
| HY - HY | VMH Fezf1 Glut | yes | 3 / 5 | 454 | 0.00 | 0.00 | no | – |
| Isocortex - ACA | L2/3 IT RSP Glut | yes | 3 / 4 | 503 | 0.00 | 0.00 | no | – |
| Isocortex - ACA | L5 IT CTX Glut | yes | 3 / 5 | 6,160 | 0.32 | 0.33 | no | – |
| Isocortex - ACA | Sncg Gaba | yes | 3 / 5 | 379 | 0.00 | 0.00 | no | – |
| Isocortex - ACA | Vip Gaba | yes | 3 / 5 | 1,606 | 0.00 | 0.00 | no | – |
| Isocortex - AI | CLA-EPd-CTX Car3 Glut | yes | 2 / 4 | 690 | 0.00 | 0.00 | no | – |
| Isocortex - AI | Lamp5 Lhx6 Gaba | yes | 2 / 2 | 205 | 0.00 | 0.00 | no | – |
| Isocortex - AI | Pvalb chandelier Gaba | yes | 2 / 2 | 151 | 0.00 | 0.00 | no | – |
| Isocortex - AI | Sncg Gaba | yes | 3 / 4 | 607 | 0.00 | 0.00 | no | – |
| Isocortex - RSP | Pvalb Gaba | yes | 2 / 3 | 292 | 0.00 | 0.00 | no | – |
| MB - PAG-RAmb | CS-PRNr-DR En1 Sox2 Gaba | yes | 6 / 2 | 400 | 0.00 | 0.00 | no | – |
| MB - PAG-RAmb | LDT-PCG St18 Gaba | yes | 3 / 2 | 256 | 0.00 | 0.00 | no | – |
| MB - PAG-RAmb | PAG-RN Nkx2-2 Otx1 Gaba | yes | 8 / 5 | 3,125 | 0.31 | 0.30 | no | – |
| MB - PAG-RAmb | PAG-SC Neurod2 Meis2 Glut | yes | 8 / 5 | 1,563 | 0.00 | 0.00 | no | – |
| MB - PAG-RAmb | SCdg-PAG Tfap2b Glut | yes | 8 / 4 | 823 | 0.00 | 0.00 | no | – |
| MB - VTA-SN | MRN Pou3f1 C1ql4 Glut | yes | 4 / 3 | 155 | 0.00 | 0.00 | no | – |
| P - Pmot/sat-ant | CS-RPO Meis2 Gaba | yes | 5 / 5 | 1,188 | 0.00 | 0.00 | no | – |
| P - Pmot/sat-ant | MB-MY Tph2 Glut-Sero | yes | 4 / 5 | 536 | 0.00 | 0.00 | no | – |
| P - Pmot/sat-ant | PCG-PRNr Vsx2 Nkx6-1 Glut | yes | 2 / 5 | 257 | 0.00 | 0.00 | no | – |
| P - Pmot/sat-ant | PRC-PAG Pax6 Glut | yes | 2 / 5 | 376 | 0.00 | 0.00 | no | – |
| P - Pmot/sat-post | B-PB Nr4a2 Glut | yes | 4 / 4 | 362 | 0.00 | 0.00 | no | – |
| P - Pmot/sat-post | CS-PRNr-DR En1 Sox2 Gaba | yes | 3 / 3 | 238 | 0.00 | 0.00 | no | – |
| P - Pmot/sat-post | LDT-PCG St18 Gaba | yes | 5 / 5 | 1,211 | 0.00 | 0.00 | no | – |
| P - Pmot/sat-post | LDT-PCG-CS Gata3 Lhx1 Gaba | yes | 5 / 5 | 910 | 0.05 | 0.06 | no | – |
| PAL - PAL | TRS-BAC Sln Glut | yes | 5 / 2 | 429 | 0.00 | 0.00 | no | – |
| STR - STRd | OB-STR-CTX Inh IMN | yes | 2 / 3 | 447 | 0.00 | 0.00 | no | – |
| STR - STRv | OB-STR-CTX Inh IMN | yes | 3 / 2 | 133 | 0.00 | 0.00 | no | – |
| STR - sAMY | Lamp5 Gaba | yes | 6 / 3 | 440 | 0.00 | 0.00 | no | – |
| HPF - PAR-POST-PRE-SUB-ProS | CT SUB Glut | yes | 2 / 5 | 3,614 | 0.41 | 0.40 | no | – |
| HPF - PAR-POST-PRE-SUB-ProS | Sncg Gaba | yes | 2 / 3 | 174 | 0.23 | 0.21 | no | – |
| MB - PAG-RAmb | PAG-MRN Pou3f1 Glut | yes | 8 / 5 | 2,490 | 0.01 | 0.00 | no | – |
| Isocortex - AI | L5 ET CTX Glut | yes | 3 / 4 | 789 | 0.02 | 0.00 | no | – |
| MB - PAG-RAmb | PRC-PAG Pax6 Glut | yes | 8 / 5 | 1,757 | 0.02 | 0.00 | no | – |
| HPF - ENT | Sncg Gaba | yes | 2 / 5 | 657 | 0.06 | 0.03 | no | – |
| HY - HY | MM Foxb1 Glut | yes | 4 / 5 | 1,772 | 0.03 | 0.00 | no | – |
| Isocortex - AI | Sst Gaba | yes | 3 / 4 | 2,112 | 0.10 | 0.08 | no | – |
| MB - PAG-RAmb | CUN-PPN Evx2 Meis2 Glut | yes | 8 / 2 | 459 | 0.03 | 0.00 | no | – |
| MB - PAG-RAmb | PAG Pou4f2 Glut | yes | 8 / 5 | 6,456 | 0.03 | 0.00 | no | – |
| MB - PAG-RAmb | SCm-PAG Cdh23 Gaba | yes | 8 / 5 | 2,942 | 0.18 | 0.15 | no | – |
| P - Pmot/sat-post | CS-RPO Meis2 Gaba | yes | 4 / 5 | 518 | 0.14 | 0.10 | no | – |
| P - Pmot/sat-post | PAG-ND-PCG Onecut1 Gaba | yes | 5 / 5 | 1,121 | 0.14 | 0.11 | no | – |
| PAL - PAL | Astro-NT NN | no | 7 / 3 | 9,938 | 0.23 | 0.20 | no | – |
| HPF - PAR-POST-PRE-SUB-ProS | Astro-TE NN | no | 2 / 5 | 13,315 | 0.23 | 0.20 | no | – |
| HPF - PAR-POST-PRE-SUB-ProS | Sst Gaba | yes | 2 / 5 | 1,205 | 0.08 | 0.04 | no | – |
| Isocortex - AI | L6 CT CTX Glut | yes | 3 / 4 | 5,378 | 0.22 | 0.18 | no | – |
| Isocortex - PL-ILA-ORB | Pvalb Gaba | yes | 2 / 4 | 1,628 | 0.04 | 0.00 | no | – |
| Isocortex - PL-ILA-ORB | Sncg Gaba | yes | 2 / 4 | 479 | 0.18 | 0.14 | no | – |
| MB - PAG-RAmb | PAG Pou4f1 Bnc2 Glut | yes | 8 / 5 | 2,265 | 0.19 | 0.15 | no | – |
| MB - PAG-RAmb | PAG-SC Pou4f1 Zic1 Glut | yes | 8 / 5 | 2,067 | 0.04 | 0.00 | no | – |
| HY - HY | SCH Six6 Cdc14a Gaba | yes | 4 / 5 | 963 | 0.08 | 0.03 | no | – |
| Isocortex - ACA | L5 ET CTX Glut | yes | 3 / 5 | 1,827 | 0.17 | 0.13 | no | – |
| MB - PAG-RAmb | PAG Pou4f1 Ebf2 Glut | yes | 8 / 5 | 9,140 | 0.05 | 0.00 | no | – |
| MB - PAG-RAmb | LDT Fgf7 Gaba | yes | 6 / 2 | 391 | 0.58 | 0.52 | no | – |
| MB - PAG-RAmb | MRN-PPN-CUN Pax8 Gaba | yes | 8 / 3 | 773 | 0.06 | 0.00 | no | – |
| MB - PAG-RAmb | PRC-PAG Tcf7l2 Irx2 Glut | yes | 8 / 5 | 1,833 | 0.06 | 0.00 | no | – |
| HY - HY | Astro-NT NN | no | 4 / 5 | 22,915 | 0.50 | 0.43 | no | – |
| HY - HY | VMH Nr5a1 Glut | yes | 4 / 5 | 2,449 | 0.52 | 0.45 | no | – |
| Isocortex - PL-ILA-ORB | L6 CT CTX Glut | yes | 2 / 4 | 7,959 | 0.28 | 0.20 | no | – |
| Isocortex - RSP | L4/5 IT CTX Glut | yes | 2 / 5 | 3,401 | 0.15 | 0.06 | no | – |
| MB - VTA-SN | SMC NN | no | 2 / 3 | 677 | 9.98 | 9.89 | no | – |
| P - Pmot/sat-post | NI-RPO Gata3 Nr4a2 Gaba | yes | 4 / 5 | 849 | 0.29 | 0.21 | no | – |
| Isocortex - PL-ILA-ORB | Vip Gaba | yes | 2 / 4 | 1,540 | 0.09 | 0.00 | no | – |
| P - Pmot/sat-post | PCG-PRNr Vsx2 Nkx6-1 Glut | yes | 5 / 5 | 1,366 | 0.09 | 0.00 | no | – |
| P - Pmot/sat-post | PDTg-PCG Pax6 Gaba | yes | 5 / 5 | 3,504 | 0.67 | 0.57 | no | – |
| P - Pmot/sat-post | PRNc-NI-SG-RPO Vsx2 Nr4a2 Glut | yes | 4 / 5 | 1,158 | 0.33 | 0.24 | no | – |
| PAL - PAL | COP NN | no | 7 / 3 | 997 | 0.10 | 0.00 | no | – |
| HPF - ENT | Pvalb Gaba | yes | 2 / 7 | 1,838 | 0.13 | 0.03 | no | – |
| HY - HY | AHN-RCH-LHA Otp Fezf1 Glut | yes | 4 / 5 | 575 | 0.14 | 0.03 | no | – |
| Isocortex - AI | Lamp5 Gaba | yes | 3 / 4 | 1,563 | 0.39 | 0.29 | no | – |
| MB - PAG-RAmb | CUN Evx2 Lhx2 Glut | yes | 8 / 5 | 1,751 | 0.11 | 0.00 | no | – |
| MB - VTA-SN | SNr Six3 Gaba | yes | 8 / 6 | 1,782 | 0.11 | 0.00 | no | – |
| P - Pmot/sat-ant | CS-PRNr-PCG Tmem163 Otp Gaba | yes | 5 / 5 | 868 | 0.32 | 0.20 | no | – |
| P - Pmot/sat-post | PRC-PAG Pax6 Glut | yes | 4 / 5 | 853 | 0.12 | 0.00 | no | – |
| Isocortex - RSP | Lamp5 Gaba | yes | 2 / 4 | 524 | 0.21 | 0.08 | no | – |
| Isocortex - RSP | Sst Gaba | yes | 2 / 4 | 698 | 0.13 | 0.00 | no | – |
| HY - HY | PH-SUM Foxa1 Glut | yes | 3 / 5 | 675 | 0.14 | 0.00 | no | – |
| HY - HY | AHN-SBPV-PVHd Pdrm12 Gaba | yes | 4 / 5 | 1,231 | 0.18 | 0.03 | no | – |
| Isocortex - AI | L6 IT CTX Glut | yes | 3 / 4 | 1,221 | 0.83 | 0.67 | no | – |
| Isocortex - RSP | L6 IT CTX Glut | yes | 2 / 5 | 1,718 | 0.23 | 0.06 | no | – |
| P - Pmot/sat-post | CS-PRNr-PCG Tmem163 Otp Gaba | yes | 5 / 5 | 543 | 0.17 | 0.00 | no | – |
| Isocortex - RSP | L5 NP CTX Glut | yes | 2 / 5 | 1,798 | 0.61 | 0.43 | no | – |
| Isocortex - RSP | L6 CT CTX Glut | yes | 2 / 5 | 4,397 | 0.19 | 0.01 | no | – |
| Isocortex - PL-ILA-ORB | Lamp5 Gaba | yes | 2 / 4 | 1,000 | 0.29 | 0.10 | no | – |
| HPF - PAR-POST-PRE-SUB-ProS | ENTmv-PA-COAp Glut | yes | 2 / 5 | 768 | 0.44 | 0.24 | no | – |
| HPF - PAR-POST-PRE-SUB-ProS | NP SUB Glut | yes | 2 / 5 | 1,577 | 0.76 | 0.57 | no | – |
| MB - VTA-SN | Astro-NT NN | no | 8 / 7 | 20,712 | 0.54 | 0.32 | no | – |
| HPF - HIP | RHP-COA Ndnf Gaba | yes | 2 / 6 | 285 | 0.22 | 0.00 | no | – |
| HPF - HIP | Vip Gaba | yes | 3 / 7 | 867 | 0.22 | 0.00 | no | – |
| HY - HY | LHA-AHN-PVH Otp Trh Glut | yes | 3 / 4 | 311 | 0.28 | 0.06 | no | – |
| HPF - ENT | COP NN | no | 2 / 3 | 326 | 0.26 | 0.00 | no | – |
| P - Pmot/sat-post | PDTg Otp Olig3 Gaba | yes | 5 / 5 | 1,449 | 0.35 | 0.07 | no | – |
| STR - sAMY | Astro-NT NN | no | 2 / 4 | 5,733 | 0.34 | 0.06 | no | – |
| P - Pmot/sat-ant | PRNc Otp Gly-Gaba | yes | 5 / 5 | 1,321 | 0.55 | 0.26 | no | – |
| P - Pmot/sat-post | Peri NN | no | 2 / 5 | 1,444 | 19.11 | 18.81 | no | – |
| STR - STRd | VLMC NN | no | 2 / 4 | 250 | 18.44 | 18.10 | no | – |
| HY - HY | AHN Onecut3 Gaba | yes | 2 / 5 | 509 | 0.35 | 0.00 | no | – |
| MB - PAG-RAmb | MB-MY Tph2 Glut-Sero | yes | 8 / 5 | 1,806 | 0.94 | 0.59 | no | – |
| HY - HY | PH Pitx2 Glut | yes | 3 / 4 | 316 | 0.88 | 0.49 | no | – |
| HY - HY | SBPV-PVa Six6 Satb2 Gaba | yes | 4 / 5 | 1,060 | 0.47 | 0.08 | no | – |
| HY - HY | COP NN | no | 2 / 2 | 168 | 0.41 | 0.00 | no | – |
| MB - VTA-SN | COP NN | no | 8 / 2 | 541 | 0.49 | 0.00 | no | – |
| Isocortex - AI | L5 NP CTX Glut | yes | 3 / 4 | 1,571 | 4.26 | 3.74 | no | – |
| HPF - PAR-POST-PRE-SUB-ProS | COP NN | no | 2 / 2 | 198 | 0.57 | 0.00 | no | – |
| P - Pmot/sat-post | LDT-DTN Gata3 Nfix Gaba | yes | 5 / 5 | 840 | 1.04 | 0.45 | no | – |
| P - Pmot/sat-ant | Astro-NT NN | no | 5 / 4 | 16,499 | 0.88 | 0.25 | no | – |
| Isocortex - RSP | SMC NN | no | 2 / 4 | 405 | 7.81 | 7.17 | no | – |
| P - Pmot/sat-post | LDT Fgf7 Gaba | yes | 2 / 3 | 143 | 0.78 | 0.00 | no | – |
| HY - HY | Ependymal NN | no | 2 / 4 | 415 | 0.94 | 0.00 | no | – |
| Isocortex - PL-ILA-ORB | L5 NP CTX Glut | yes | 2 / 4 | 1,993 | 5.55 | 4.42 | no | – |
| STR - STRv | MFOL NN | no | 5 / 2 | 294 | 2.32 | 1.11 | no | – |
| Isocortex - AI | Peri NN | no | 2 / 3 | 1,018 | 25.23 | 23.83 | no | – |
| Isocortex - ACA | SMC NN | no | 3 / 3 | 500 | 11.29 | 9.78 | no | – |
| MB - VTA-SN | VLMC NN | no | 2 / 3 | 241 | 21.02 | 19.50 | no | – |
| P - Pmot/sat-ant | PDTg-PCG Pax6 Gaba | yes | 2 / 2 | 122 | 1.80 | 0.00 | no | – |
| STR - sAMY | BAM NN | no | 2 / 2 | 200 | 13.74 | 11.54 | no | – |
| HPF - ENT | VLMC NN | no | 2 / 5 | 1,164 | 11.15 | 7.63 | no | – |
| MB - PAG-RAmb | Peri NN | no | 2 / 4 | 1,494 | 15.99 | 11.70 | no | – |
| STR - STRd | SMC NN | no | 2 / 4 | 607 | 15.99 | 9.92 | no | – |
| MB - PAG-RAmb | VLMC NN | no | 2 / 3 | 447 | 24.95 | 18.49 | no | – |
| Isocortex - AI | SMC NN | no | 2 / 3 | 445 | 14.16 | 6.20 | no | – |
| Isocortex - RSP | BAM NN | no | 2 / 2 | 188 | 19.49 | 11.09 | no | – |
| STR - STRd | Peri NN | no | 3 / 4 | 1,278 | 28.53 | 19.69 | no | – |

**Supplementary Table 3**

**Supplementary Table 3. Verification of the animal-level analysis in ventral striatal D1 and D2 MSNs.** Age-associated genes, adjusted p < 0.05. For *Irak3*, the rank among all tested genes and the fold change (aged relative to adult) are given.

| **Analysis** | **Software** | **Genes, D1 MSNs** | **Genes, D2 MSNs** | ***Irak3* in D1 MSNs (rank; fold change)** | ***Irak3* in D2 MSNs (rank; fold change)** |
| --- | --- | --- | --- | --- | --- |
| Main analysis | PyDESeq2 0.5.4 | 1,310 | 897 | 3; 9.3-fold | 1; 5.0-fold |
| Independent re-analysis (code written by Gemini 3.1 Pro) | PyDESeq2 0.6.0 | 1,309 | 897 | 3; 9.3-fold | 1; 5.0-fold |
| DESeq2 in R (this study) | DESeq2 1.44.0 | 1,301 | 890 | 3; 9.3-fold | 1; 5.0-fold |
| Blinded analysis by S.G. and Q.S. | DESeq2 1.48.2 | 1,302 | 899 | 3; 9.3-fold | 1; 5.0-fold |
| S.G. and Q.S., proportion of sorted cells added to the model | DESeq2 1.48.2 | 1,235 | 864 | 1; 9.4-fold | 1; 5.0-fold |
| edgeR, quasi-likelihood F test | edgeR 4.2.2 | 753 | 508 | 3; 8.7-fold | 1; 5.0-fold |
| limma-voom | limma 3.60.6 | 765 | 514 | 3; 9.1-fold | 1; 5.0-fold |
| Significant with all three tools in R |  | 712 | 477 | yes | yes |
| Without one animal (10 runs) | PyDESeq2 0.5.4 | 796 to 1,375 | 501 to 984 | 1 to 3; 8.2- to 10.7-fold | 1 to 2; 4.7- to 5.3-fold |

*Irak3* was the only gene that met the stringent criteria for the low-to-high expression pattern in the main analysis, in the independent re-analysis, in the blinded analysis by S.G. and Q.S., and in all ten runs without one animal. The separately coded aggregation of cells per animal reproduced the count table exactly.

**Supplementary Figures 1 to 14**

Panels are marked with small letters (a, b, c) that run through each figure.

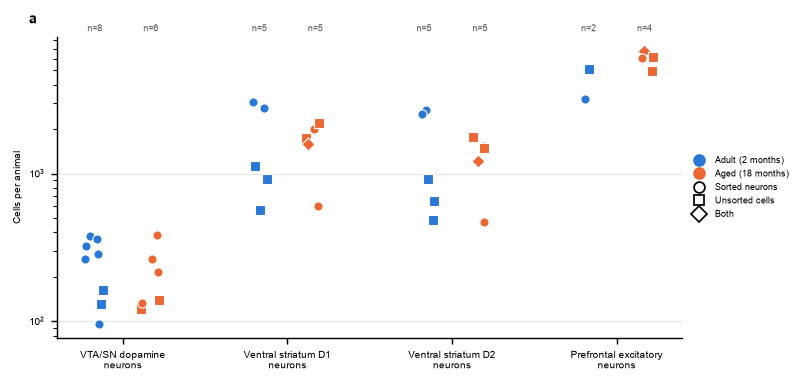

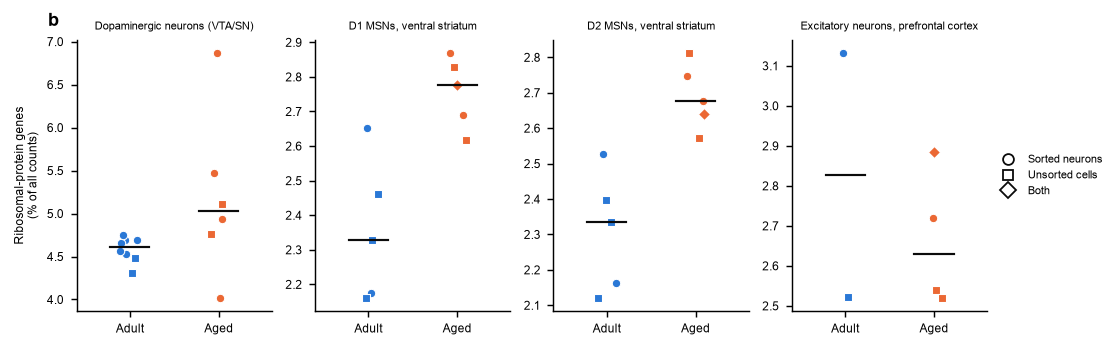

**Supplementary Figure 1. Animals, cell numbers, and a quality measure.** Related to Figure 2. Discovery dataset of Jin et al. (2025) (single-cell RNA sequencing, not spatial). **a.** Number of cells per animal in each of the four neuronal groups: dopaminergic neurons of the ventral tegmental area and substantia nigra, D1 and D2 MSNs of the ventral striatum, and excitatory neurons of the prefrontal cortex. Blue, adult; orange, aged. The symbol shape indicates how the cells were collected (sorted neurons, unsorted cells, or both). n, number of animals. **b.** Proportion of counts from ribosomal-protein genes per animal in the same four groups. Line, median.

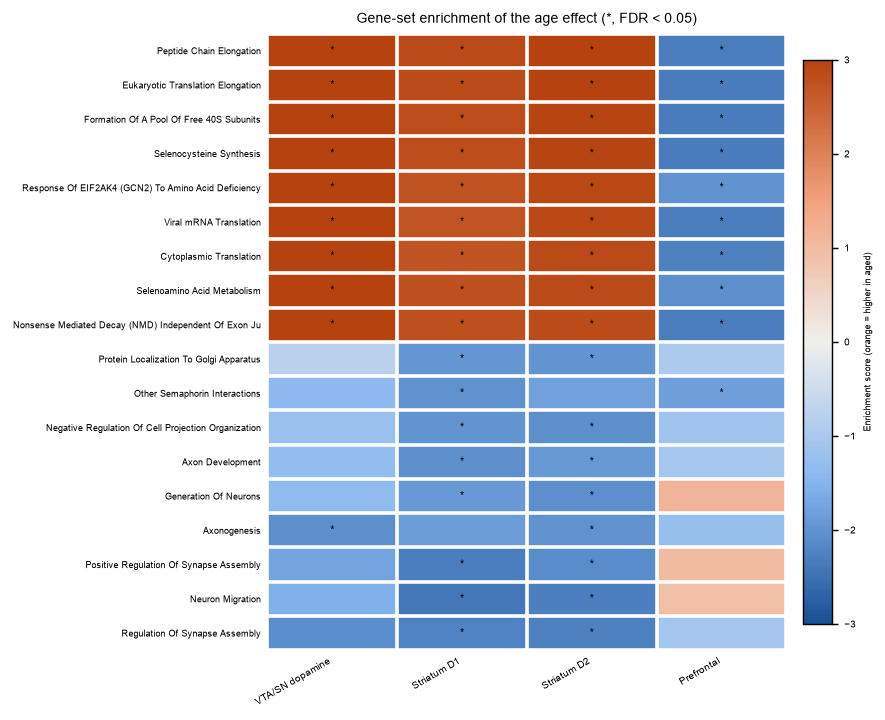

**Supplementary Figure 2. Gene-set enrichment of the age effect in each neuronal group.** Related to Figure 2. Discovery dataset (single-cell RNA sequencing, not spatial). Preranked gene-set enrichment analysis of the animal-level age effect in the four neuronal groups named below the heatmap. Color, normalized enrichment score (orange, higher in aged animals; blue, lower in aged animals). Asterisk, false discovery rate below 0.05.

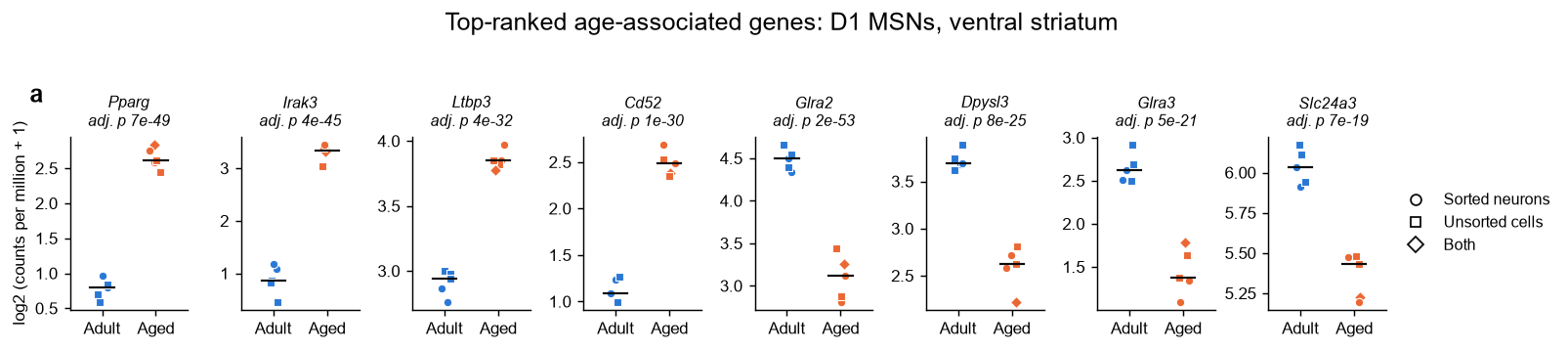

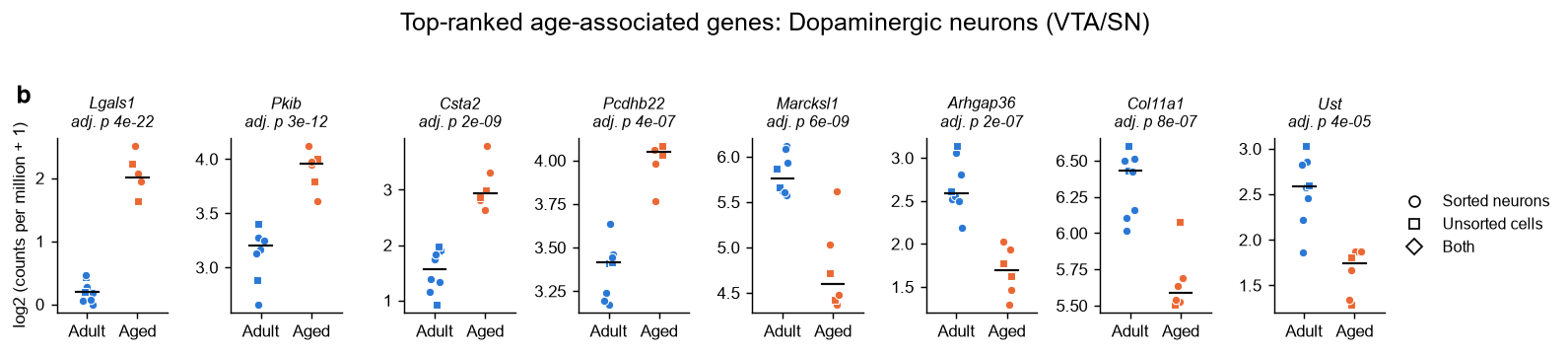

**Supplementary Figure 3. Top-ranked aging genes in individual animals.** Related to Figure 2. Discovery dataset (single-cell RNA sequencing, not spatial). Expression of the top-ranked age-associated genes in individual animals. **a.** D1 MSNs of the ventral striatum. **b.** Dopaminergic neurons of the ventral tegmental area and substantia nigra. Each point represents one animal (blue, adult; orange, aged), and the symbol shape indicates the collection method. Line, median. The adjusted p value of the animal-level test is shown above each panel. Expression is given as log2 (CPM + 1).

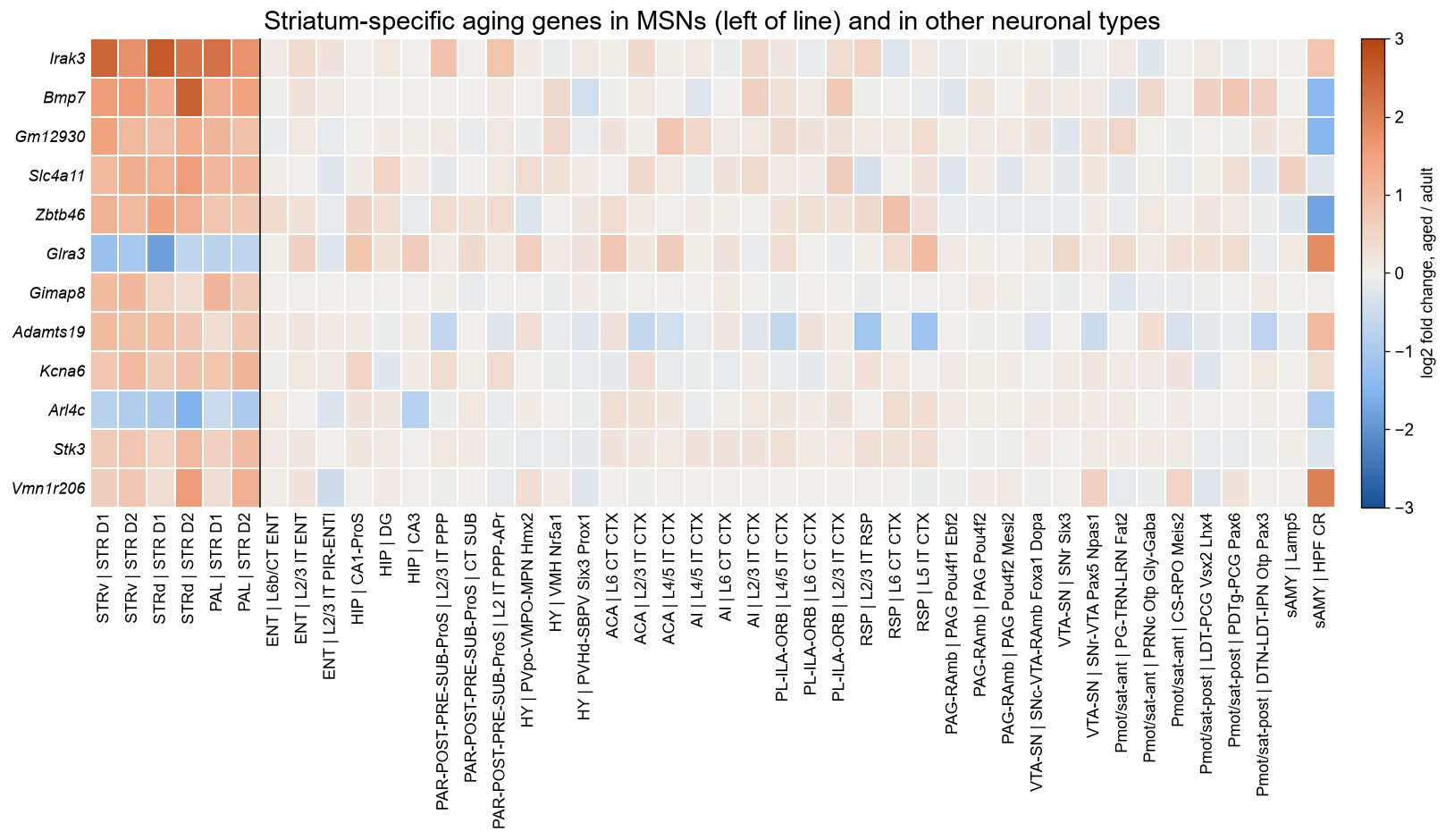

**Supplementary Figure 4. The striatum-specific aging genes across neuronal types of the atlas.** Related to Figure 3. Discovery dataset (single-cell RNA sequencing, not spatial). Log2 fold change (aged versus adult) of the top striatum-specific aging genes. Columns to the left of the line, D1 and D2 MSNs from the ventral striatum, dorsal striatum, and pallidum dissections. Columns to the right of the line, the most abundant neuronal types of the other brain regions.

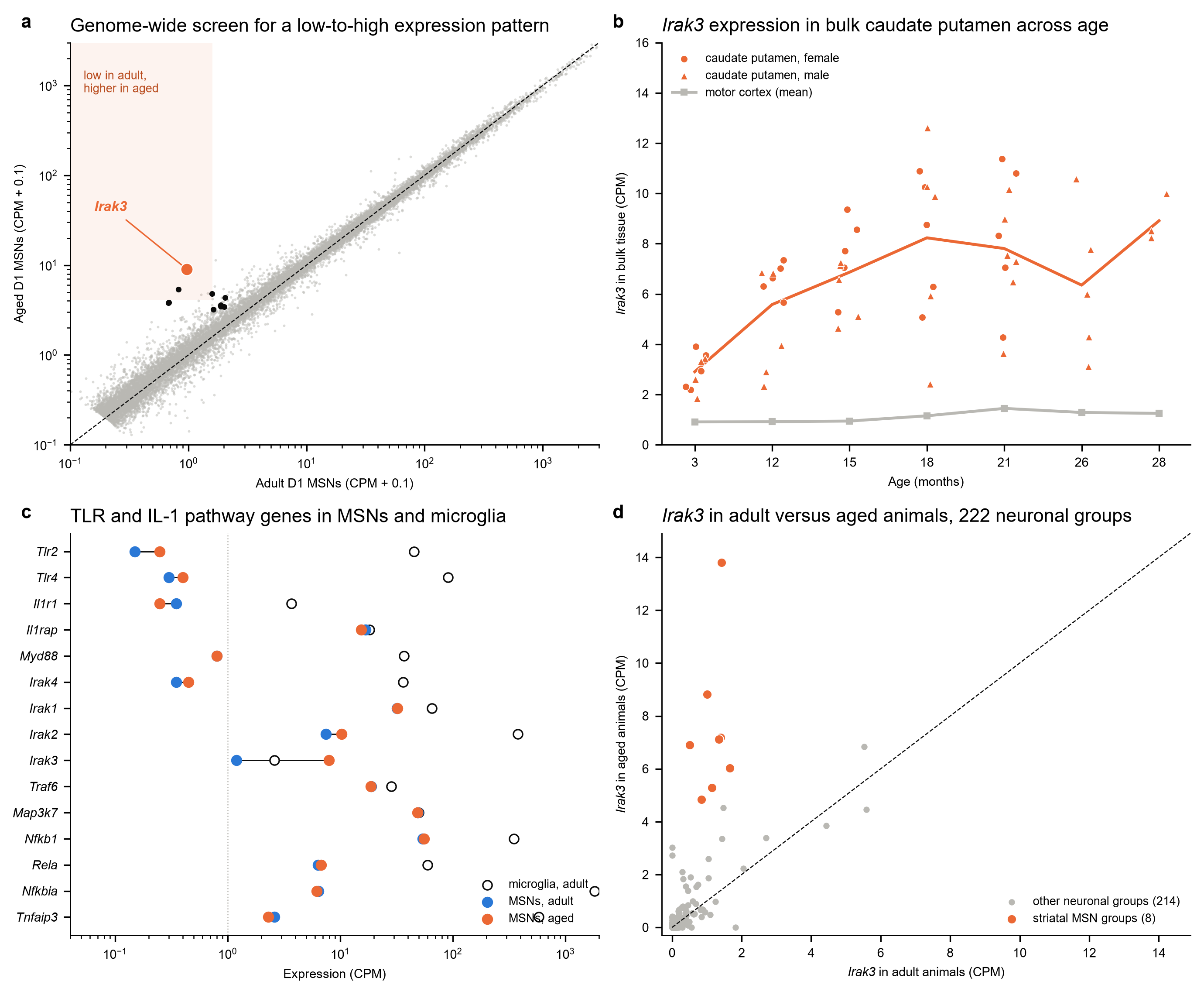

**Supplementary Figure 5. *Irak3* is the only gene with a low-to-high expression pattern in medium spiny neurons, and the increase is evident by middle age.** Related to Figures 3 and 4. **a.** Every gene in D1 MSNs of the ventral striatum (discovery dataset; single-cell RNA sequencing, not spatial): mean of the adult animals versus mean of the aged animals. Shaded area, low expression in adult animals (at most 1.5 CPM) and high expression in aged animals (at least 4 CPM). *Irak3* (orange) was the only one of 32,285 genes that met the stringent criteria in both D1 and D2 MSNs; black, the other genes that met the less stringent criteria. **b.** *Irak3* expression in the bulk tissue of Hahn et al. (2023) (bulk RNA sequencing at seven ages, not spatial). Orange, caudate putamen, one symbol per sample (58 samples; circles, females; triangles, males) and the mean per age; gray, mean in the motor cortex. The increase was evident at 12 months (1.9-fold; p = 0.006) and reached a plateau at approximately 18 months. **c.** Genes of the pathway in which IRAK-M acts in immune cells, in MSNs (blue, adult; orange, aged) and in microglia of adult animals (open circles) of the ventral striatum (discovery dataset; pooled CPM). The receptors and adaptors at the start of the pathway (*Tlr2*, *Tlr4*, *Il1r1*, *Myd88*, and *Irak4*) were expressed at relatively low levels in MSNs (below 1 CPM), and apart from *Irak3* the pathway changed little with age. **d.** *Irak3* expression in adult versus aged animals in each of 222 neuronal groups of the discovery dataset. Orange, the eight striatal MSN groups; gray, all other neuronal groups.

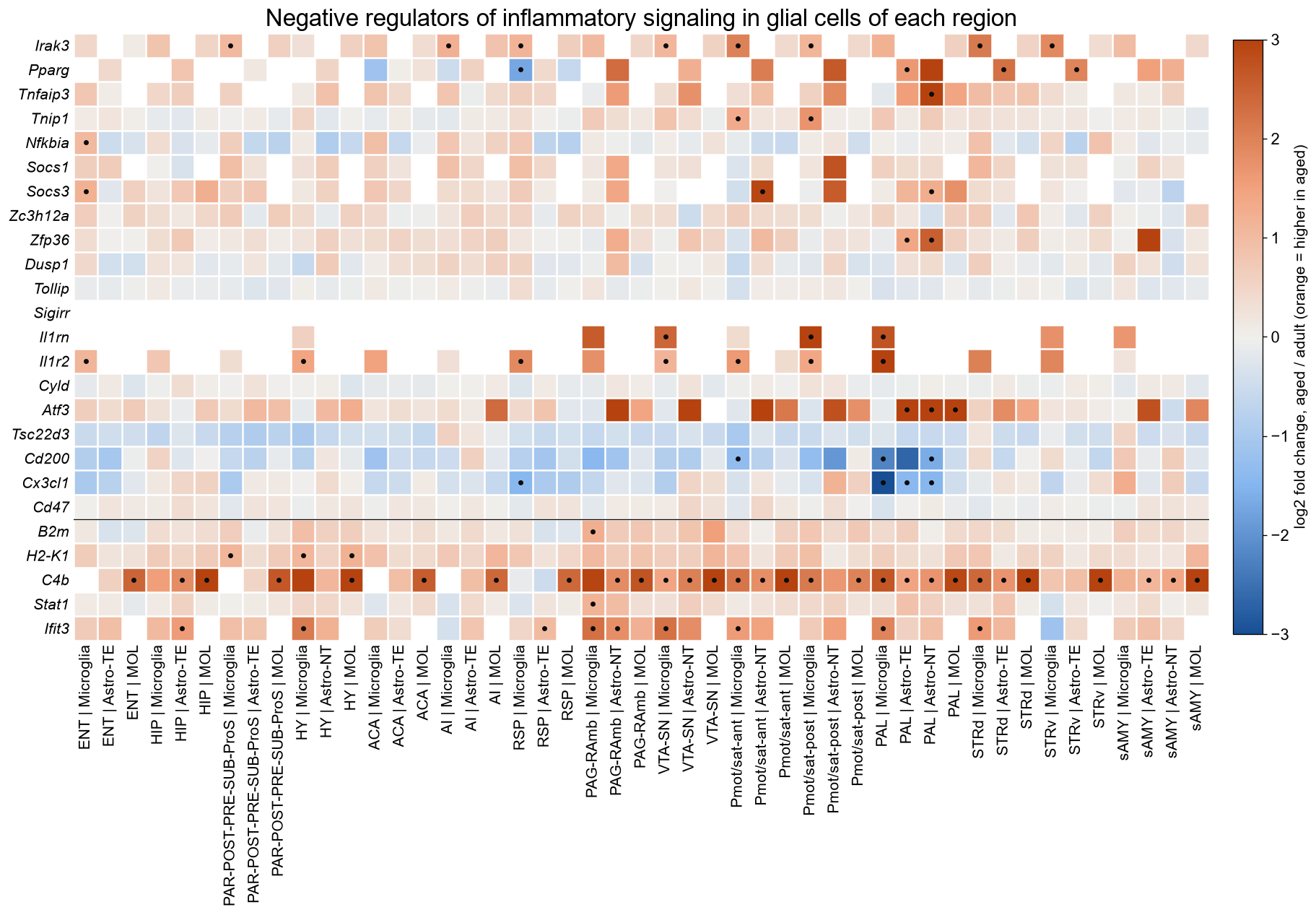

**Supplementary Figure 6. *Irak3* among negative regulators of inflammatory signaling in glial cells across brain regions.** Related to Figure 3. Discovery dataset (single-cell RNA sequencing, not spatial). Log2 fold change (aged versus adult) of genes that restrain inflammatory signaling, in the glial cell types of each region (microglia, astrocytes, and mature oligodendrocytes). Dot, the values of adult and aged animals do not overlap and the change is at least 2-fold. Blank, expression below 1 CPM. Genes below the line are immune-activation genes, shown for comparison. *Irak3* expression also increases in glial cells of several regions.

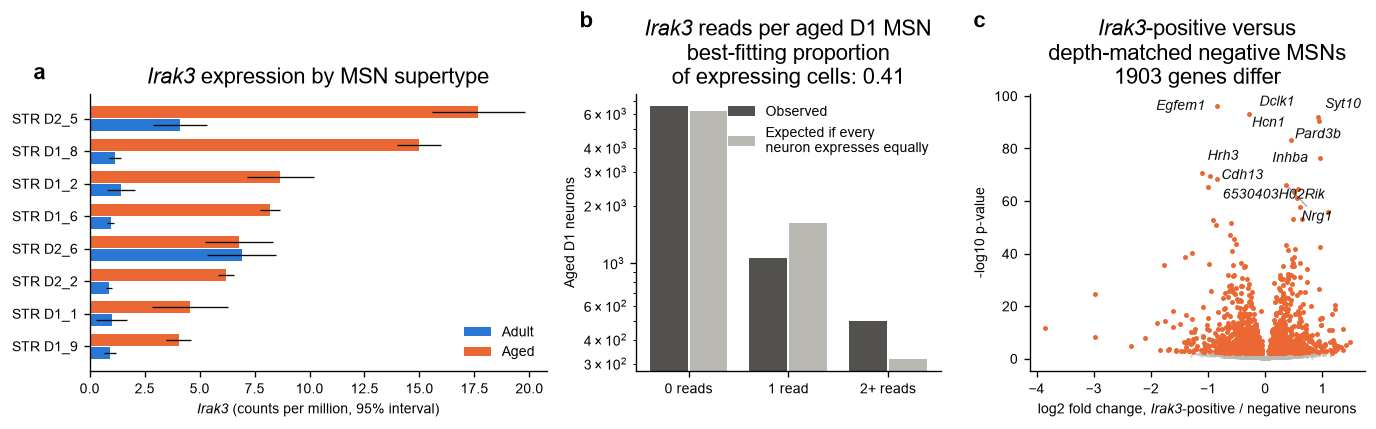

**Supplementary Figure 7. Striatal neurons that express *Irak3* in aged animals.** Related to Figure 3. Discovery dataset (single-cell RNA sequencing, not spatial), ventral striatum. **a.** *Irak3* expression by MSN supertype (CPM with 95% interval; blue, adult; orange, aged). **b.** Number of aged D1 MSNs with 0, 1, or at least 2 *Irak3* reads (dark gray, observed) compared with the number expected if every neuron expressed *Irak3* at the same level (light gray); the best-fitting proportion of expressing neurons was 0.41. **c.** *Irak3*-positive versus depth-matched *Irak3*-negative MSNs from the same aged animals; approximately 1,900 other genes differed. Part of this difference reflects the position of the cells (Figure 6 and Supplementary Figure 14) and should therefore not be interpreted as a separate cell state.

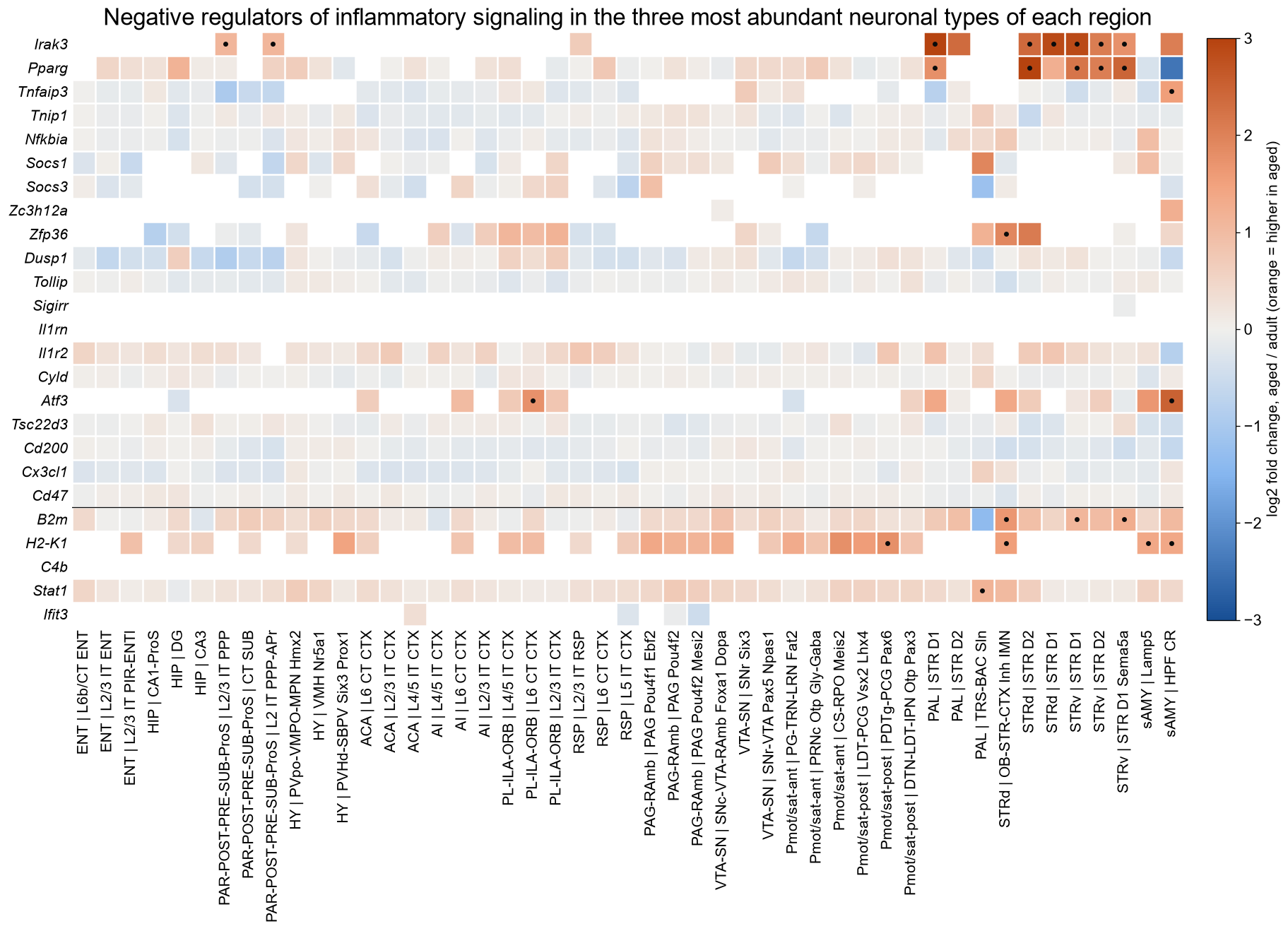

**Supplementary Figure 8. *Irak3* among negative regulators of inflammatory signaling in neurons across brain regions.** Related to Figure 3. Discovery dataset (single-cell RNA sequencing, not spatial). Log2 fold change (aged versus adult) of genes that restrain inflammatory signaling, in the three most abundant neuronal types of each region. Dot, the values of adult and aged animals do not overlap and the change is at least 2-fold. Blank, expression below 1 CPM. Genes below the line are immune-activation genes, shown for comparison. Among neurons, the increase in *Irak3* expression is concentrated in striatal MSNs. *Pparg* is shown for completeness; its increase did not replicate in the other datasets.

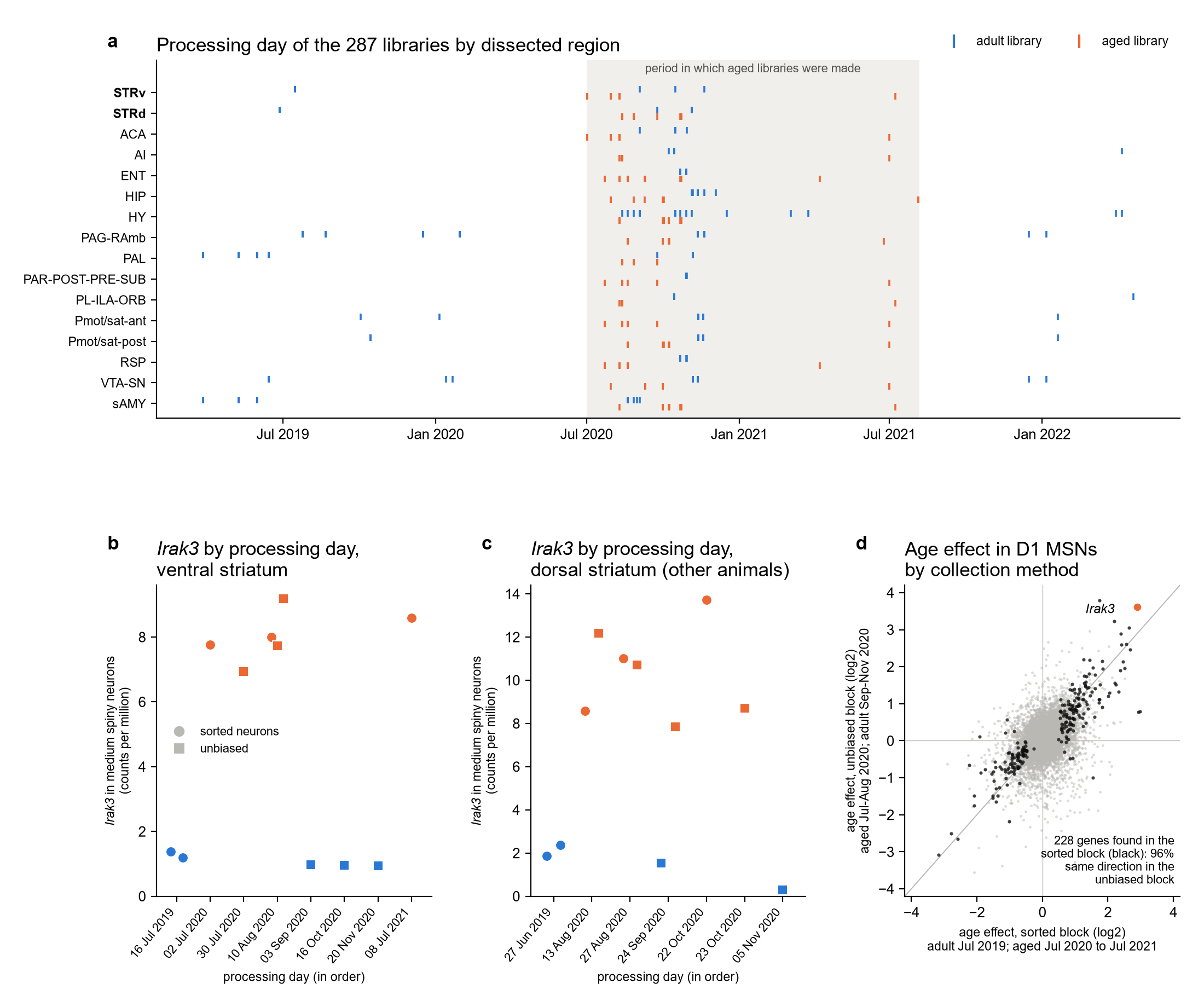

**Supplementary Figure 9. The age-associated genes follow age and not the day on which the libraries were prepared.** Related to Figure 2. Discovery dataset (single-cell RNA sequencing, not spatial). **a.** Day on which each of the 287 libraries was prepared, read from the library name, by dissected region (blue, adult; orange, aged; gray band, the period in which the aged libraries were prepared, July 2020 to August 2021). About half of the adult libraries (72 of 147) were prepared within this period. **b.** *Irak3* expression in ventral striatal MSNs for each animal and collection method, in order of processing day (circle, sorted neurons; square, unbiased collection). Adult and aged days alternated and *Irak3* expression followed age: every adult sample was at or below 1.4 CPM and every aged sample at or above 6.9 CPM. **c.** The same for the dorsal striatum, which was obtained from other animals on other days; on 24 September 2020, one adult and one aged animal were processed on the same day. The dorsal samples contained only 25 to 127 MSNs each. **d.** Age effect in D1 MSNs computed separately in the two collection blocks, which were prepared at different times and in opposite order (sorted neurons, adult first; unbiased collection, aged first). Gray, all 17,394 genes tested in both blocks; black, the 228 genes that were significant in the sorted block, of which 96% changed in the same direction in the unbiased block.

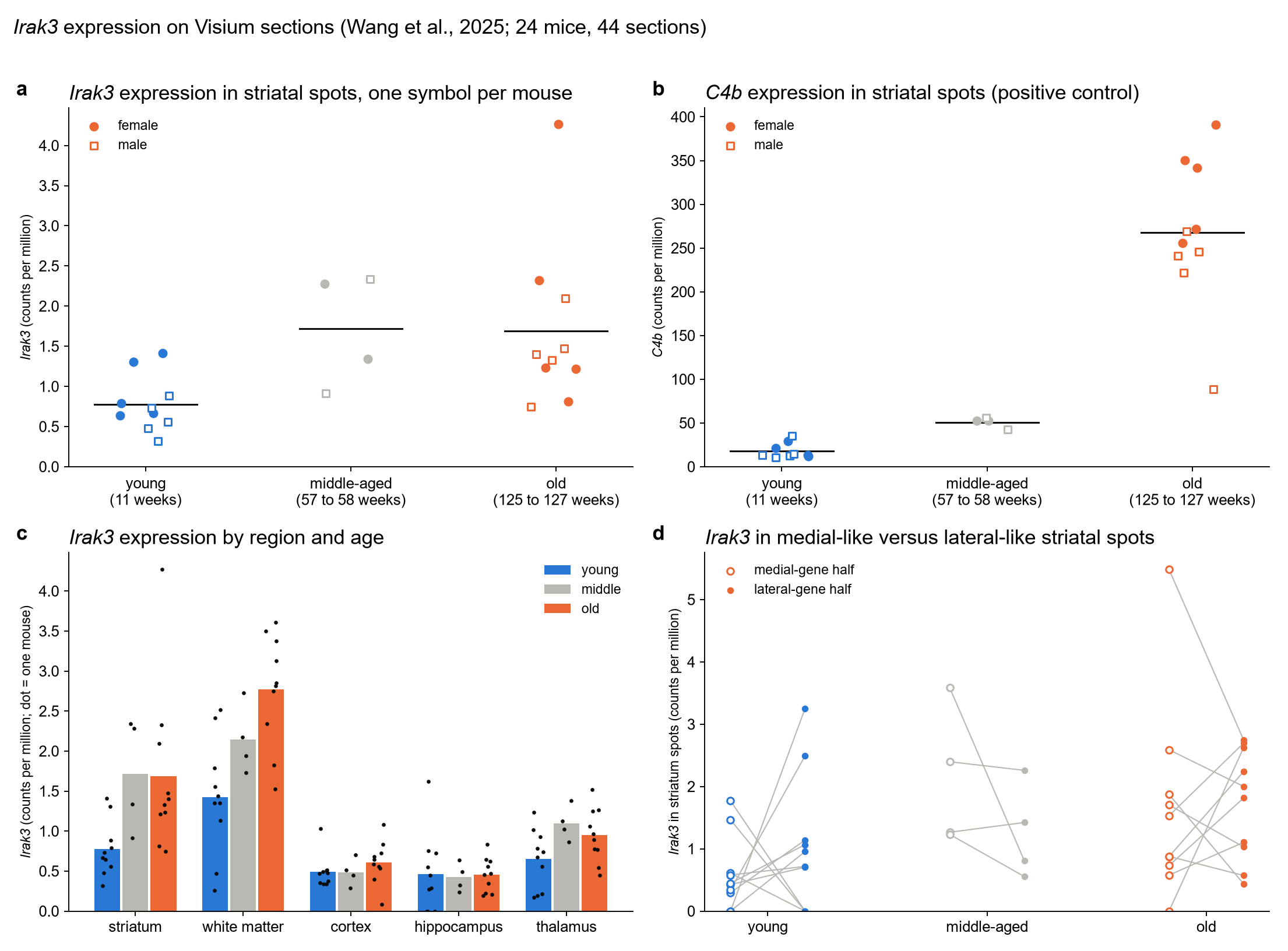

**Supplementary Figure 10. *Irak3* expression increases with age on tissue sections in the larger Visium dataset of Wang et al. (2025).** Related to Figure 4. Spatial transcriptomics (standard Visium; GEO GSE233983). Coronal sections at the level of the hippocampus from young (11 weeks), middle-aged (57 to 58 weeks), and old (125 to 127 weeks) C57BL/6JN mice of both sexes (10, 4, and 10 mice; 44 sections; sections from the same mouse were pooled). Spots were assigned to regions by marker genes. **a.** *Irak3* expression in striatal spots, one symbol per mouse (filled circle, female; open square, male); line, mean. *Irak3* expression was 2.2-fold higher in old than in young mice (1.69 versus 0.78 CPM; Mann-Whitney p = 0.006; Spearman correlation with age 0.51, p = 0.01). **b.** The known aging gene *C4b* in the same spots, as a control. **c.** *Irak3* expression by region and age; it also increased in white matter (1.9-fold; p = 0.002) and did not change in the hippocampus. **d.** *Irak3* expression in the medial-like and lateral-like halves of the striatal spots (line, one mouse); there was no difference in old mice (1.62 versus 1.73 CPM). *Irak3* reads were sparse (1 to 18 per mouse in the striatum), and each spot contains several cell types. The figure therefore shows an increase in striatal tissue but does not identify the cells that express *Irak3*.

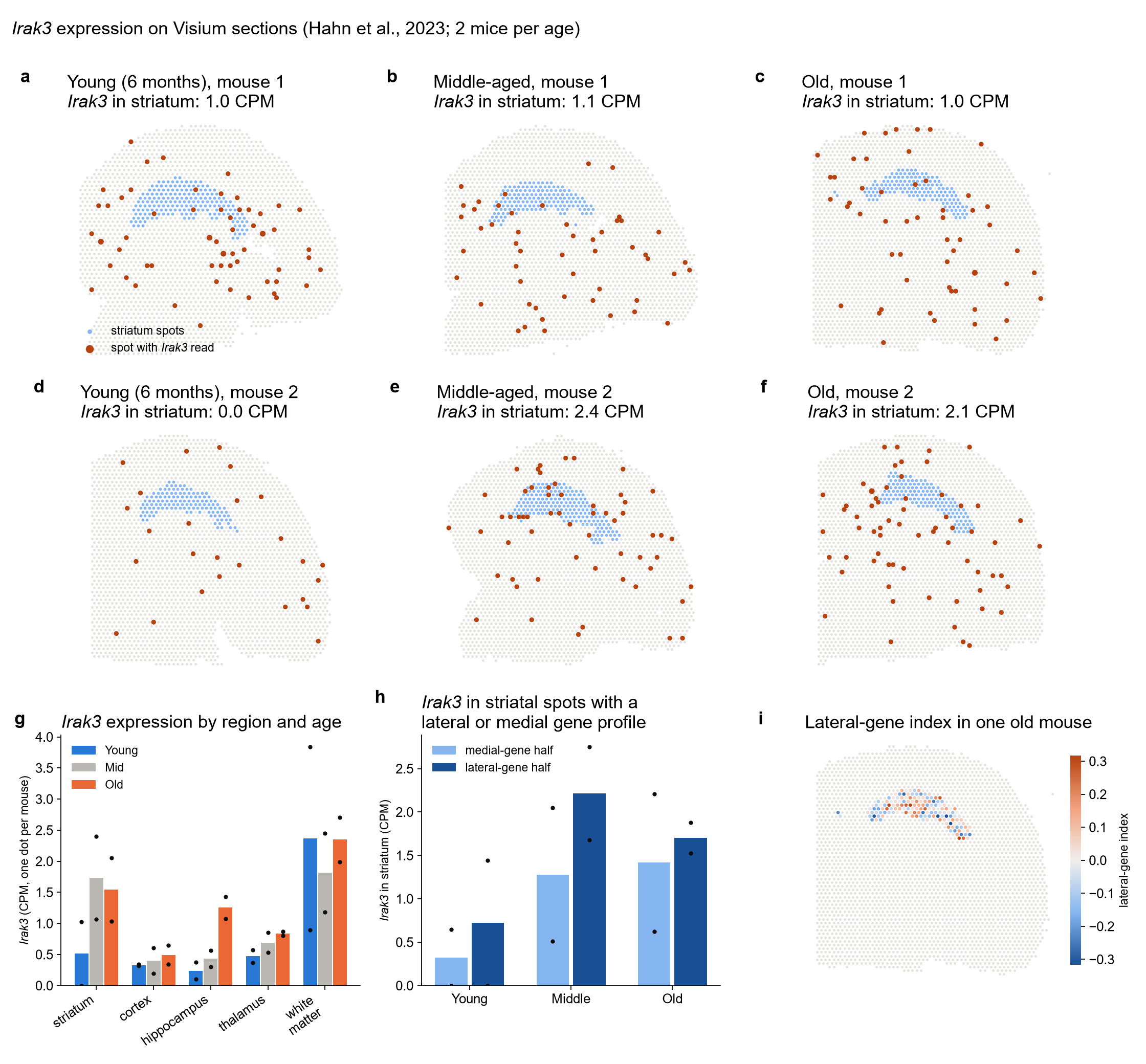

**Supplementary Figure 11. *Irak3* on tissue sections across age in the Visium dataset of Hahn et al. (2023).** Related to Figure 4. Spatial transcriptomics (standard Visium); two mice per age (young, 6 months; middle-aged; old). **a–f.** The six sections (**a–c**, mouse 1; **d–f**, mouse 2; young, middle-aged, and old from left to right). Gray, all spots; light blue, spots assigned to the striatum by marker genes; dark orange, spots with at least one *Irak3* read. **g.** *Irak3* expression by region and age (one dot per mouse). **h.** *Irak3* expression in the lateral-gene and medial-gene halves of the striatal spots. **i.** Lateral-gene index in one old mouse. Only 0 to 14 *Irak3* reads were detected per striatum, which is too few to test the finding. The sections were cut at the level of the hippocampus and contain only a small part of the striatum.

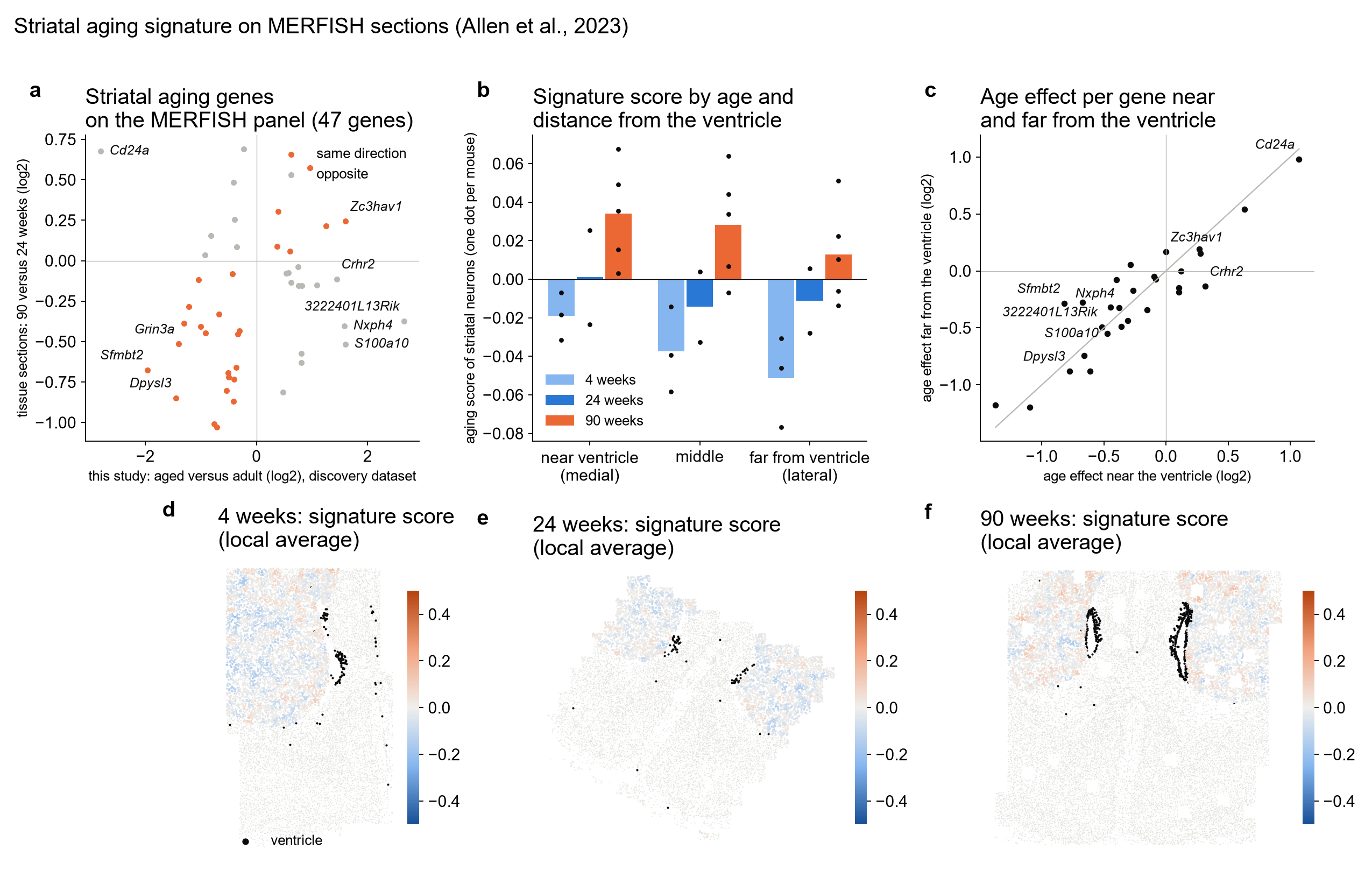

**Supplementary Figure 12. The striatal aging signature on tissue sections of aged mice in the MERFISH dataset of Allen et al. (2023).** Related to Figure 4. Spatial data (MERFISH); mice aged 4, 24, and 90 weeks (12 mice; 416-gene panel, of which 374 genes are in the released file; *Irak3* is not on the panel). **a.** The 47 striatal aging genes that are on the panel: effect in the discovery dataset versus the difference between 90 and 24 weeks in striatal MSNs on the sections; 55% changed in the same direction, which is at chance level. **b.** Score built from these genes, by distance from the ventricle (medial to lateral; one dot per mouse). **c.** Age effect near and far from the ventricle for each gene. **d–f.** One section per age; color, local average of the score; black, ventricle. Most of the 47 genes were detected at very low levels in striatal neurons on these sections.

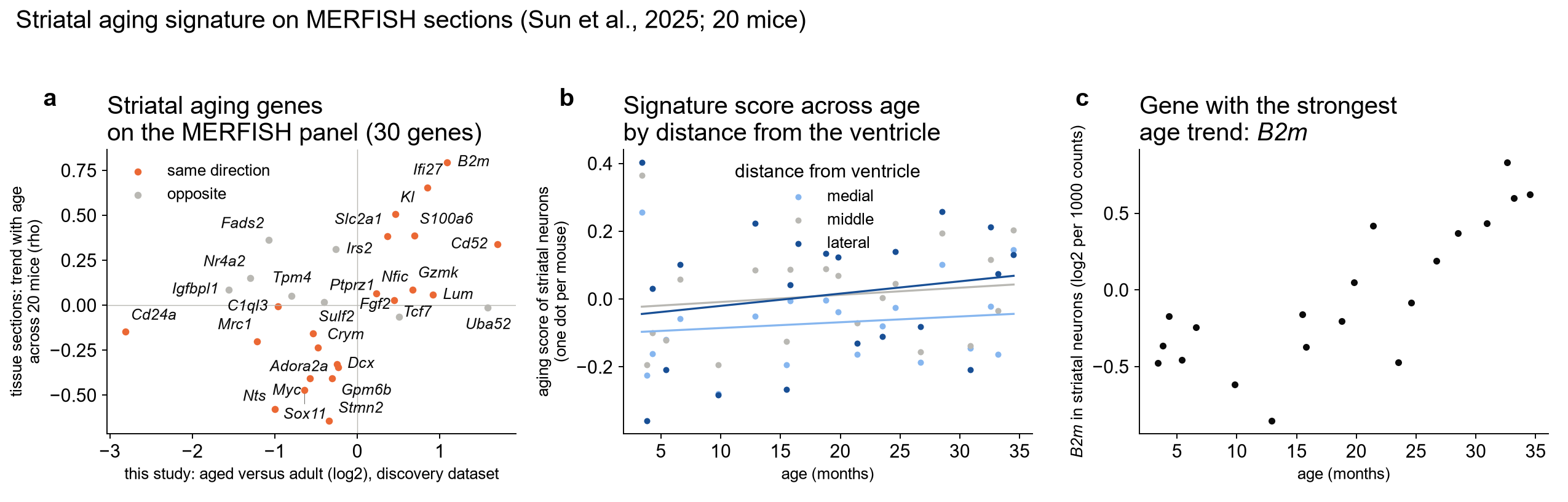

**Supplementary Figure 13. The striatal aging signature on tissue sections across the lifespan in the MERFISH dataset of Sun et al. (2025).** Related to Figure 4. Spatial data (MERFISH); 20 mice aged 3.4 to 34.5 months (300-gene panel; *Irak3* is not on the panel). **a.** The 30 striatal aging genes that are on the panel: effect in the discovery dataset versus the correlation with age across the 20 mice in striatal MSNs; 22 of 30 genes (73%) changed in the same direction (80% when the two sets of mice were analyzed separately). **b.** Score built from the three well-detected genes versus age, by distance from the ventricle; the number of genes was too small to test for a gradient. **c.** *B2m*, the gene with the strongest age trend among them.

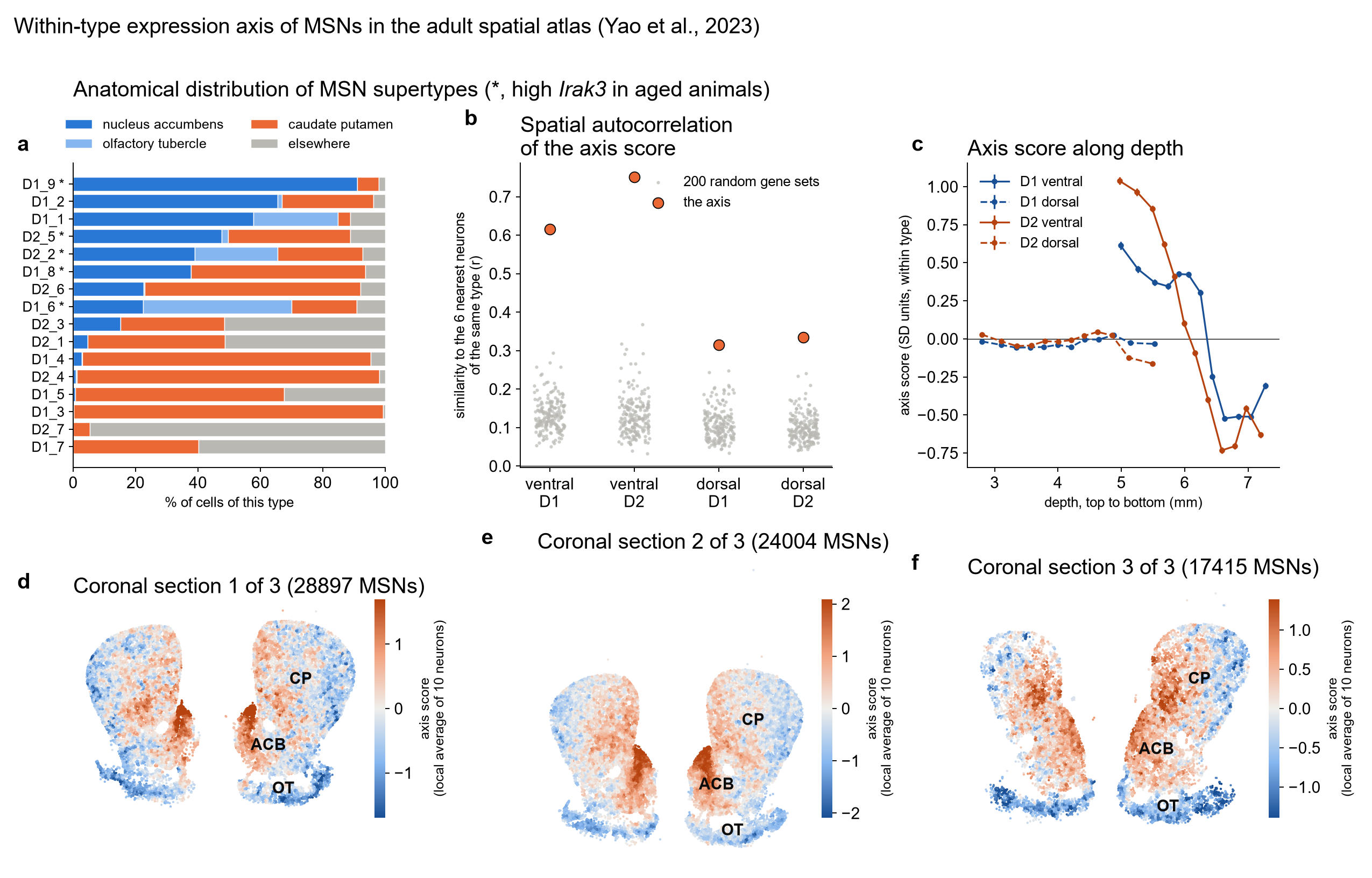

**Supplementary Figure 14. The within-type expression axis of medium spiny neurons on the adult spatial atlas.** Related to Figures 5 and 6. Spatial data: adult mouse atlas of Yao et al. (2023) (MERFISH; one brain; 217,120 striatal D1 and D2 MSNs). **a.** Proportion of each MSN supertype located in the nucleus accumbens, olfactory tubercle, caudate putamen, or elsewhere; an asterisk marks the supertypes with the highest *Irak3* expression in aged animals of the discovery dataset. **b.** Correlation of the axis score between a neuron and its six nearest neighbors of the same supertype in the same section (orange), compared with 200 permutations of the gene weights (gray). **c.** Score along depth. **d–f.** Three coronal sections from anterior to posterior; color, local average of the score. The score is high in the nucleus accumbens and medial striatum and low in the olfactory tubercle and lateral striatum. ACB, nucleus accumbens; CP, caudate putamen; OT, olfactory tubercle.
